# Dissecting the effects of calcium and temperature on the structural gating transitions of a mammalian TRPM5 channel

**DOI:** 10.64898/2026.12.09.772601

**Authors:** Sebastian J. Karuppan, Andrés Jara-Oseguera, Lejla Zubcevic

**Author notes:** Correspondence to: Andrés Jara-Oseguera Lejla Zubcevic.

## Abstract

Transient Receptor Potential Melastatin 5 (TRPM5) plays a well-documented role in taste, insulin secretion, metabolic function, and feeding. It is primarily activated by Ca^2+^ binding to two distinct sites, one in the cytoplasmic domain and the other within the transmembrane Voltage Sensing Like Domain (VSLD). TRPM5 activity is also modulated by other stimuli, such as warm temperatures and voltage. However, it remains unclear how TRPM5 channel modulators interact to shape TRPM5 channel activity. We therefore set out to dissect the synergistic effects of endogenous regulatory stimuli, i.e. the concentration of intracellular Ca^2+^ and temperature, on channel activity using cryo-EM and electrophysiology. Here we show that warm temperature and Ca^2+^ binding at the cytoplasmic site converge on a common mechanism to prime the channel for opening by favoring the formation of a cytoplasmic inter-protomer interface, which we term the rib helix interface. Structures determined at warm temperatures in the presence of Ca^2+^ show that Ca^2+^ binding to both the cytoplasmic and the VSLD sites further tightens the rib helix interface, allowing the cytoplasmic domains to engage directly with the transmembrane domains to enable channel gating. Our study provides insight into how two endogenous factors regulate a mammalian TRPM5 through the formation of key inter-protomer interfaces.

## Introduction

The Transient Receptor Potential Melastatin (TRPM) family of tetrameric cation channels encompasses eight members (TRPM1-TRPM8) that are involved in a wide range of biological functions, from temperature sensing and taste transduction^1–4^ to regulation of cardiac function^5^, inflammatory pain, and insulin secretion^6–8^. TRPM5 is activated by Ca^2+^ binding to a cytoplasmic and a transmembrane site (Supplementary Data Fig. 1), and, unlike most TRP channels, it is permeable only to monovalent cations^9^. In addition to Ca^2+^, TRPM5 activity is modulated by several physical and chemical stimuli such as warm temperatures, membrane voltage, protons, lipids, and natural products^10–12^. TRPM5 plays a well-documented role in insulin secretion, and more recent studies have implicated it further into the biology of metabolism and feeding. Namely, TRPM5 also appears to mediate the effects of the Glucagon-like Peptide 1 (GLP-1), the hormone released in the gut after eating, and is necessary for the function of GLP-1 analog anti-obesity drugs^13,14^. In addition, TRPM5-expressing tanycytes, specialized glial cells, play a role in sensing metabolic signals, regulating blood sugar levels, and enabling proper metabolic function^15^.

Because of its role in metabolism, TRPM5 has long been viewed as a promising target for the treatment of obesity, diabetes, and related metabolic disorders^10^. However, pharmacological targeting of TRPM5 has been met with several obstacles largely caused by the polymodal regulation of the channel. Specifically, it remains unclear how different TRPM5 channel modulators interact to shape TRPM5 channel activation and rapid desensitization observed in mammalian orthologues^11,16^. In this regard, it is particularly important to understand the synergistic effects of the primary endogenous stimuli, i.e. the dynamic concentration of intracellular Ca^2+^ and temperature, on channel function.

Our previous work on a mammalian TRPM5 channel revealed that activation and desensitization involve large conformational changes in the cytoplasmic Melastatin Homology Repeat (MHR) domains which alter the coupling between the individual protomers in the homotetrameric TRPM5 complex^16^. However, some important questions remained unanswered. First, how does temperature affect the conformational landscape of TRPM5? Second, what are the similarities and differences between the molecular mechanisms through which Ca²⁺ binding and warm temperature modulate TRPM5 channel function? Third, what are the individual contributions to channel opening of the two Ca^2+^ binding sites in TRPM5?

To address these questions, we collected and analyzed cryo-EM and electrophysiological data of Ca^2+^-dependent activation of rat TRPM5 channel at cool and warm temperatures. Here we show that warm temperature and Ca^2+^ binding at the cytoplasmic site favor a similar conformational change involving the formation of interprotomer coupling contacts within the cytoplasmic domain that prime the channel for opening. In addition, our data shows that Ca^2+^-binding to both the cytoplasmic and transmembrane sites in TRPM5 favors a conformational change that further tightens the coupling of the cytoplasmic interfaces and leads to engagement of the cytoplasmic domains with the transmembrane domain, and to conformational changes in the pore and transmembrane domain. Our study allows us to understand how the two distinct Ca^2+^ sites, as well as warm temperature, contribute to TRPM5 regulation and highlights the important role of the cytoplasmic inter-protomer interfaces in this process.

## Results

### Warm temperature positively modulates TRPM5 function

To determine how rat TRPM5 activation is impacted by warm temperatures, we measured the currents elicited by voltage ramps from -140 to +200 mV while the temperature was increased from 20 °C to ∼ 45 °C in inside-out patches excised from TRPM5-expressing cells. In the absence of intracellular Ca^2+^ (5 mM EGTA), heating-evoked currents had a temperature-dependence comparable to that of ion diffusion and lacked the outwardly rectifying voltage-dependence of TRPM5-mediated currents elicited by 1.5 μM Ca^2+^ in the same patches at room temperature (Fig. 1a-b, left panels). This indicates that heat is not sufficient to activate TRPM5 if no Ca^2+^ is present. We next tested the effect of temperature in the presence of low intracellular Ca^2+^ concentrations (0.6 and 1.5 μM) at which TRPM5 activation is limited, making it possible to determine if heating can cause further channel activation. Under these conditions, heating over the interval between 20 °C and 30 °C had a modest positive effect on TRPM5 currents at depolarized potentials, leading to an increase in current magnitude of about 3-fold (Fig. 1a-b, middle and right panels), which is about 2-fold higher than the increase expected solely due to ion diffusion. At negative membrane potentials, the effect of temperature on TRPM5 gating was only apparent in the presence of 1.5 μM Ca^2+^ but not 0.6 μM, likely because at 0.6 μM Ca^2+^ there is negligible TRPM5 activity at negative membrane potentials. Importantly, for both concentrations of intracellular Ca^2+^ we observed a pronounced decay in current amplitude at temperatures higher than 30°C (Fig. 1a-b, right and middle panels). This suggests that warm temperatures accelerate mammalian TRPM5 channel desensitization at sub-activating concentrations of Ca^2+^, severely limiting the observed temperature-dependent increase in TRPM5 current magnitude.

**Fig. 1.**
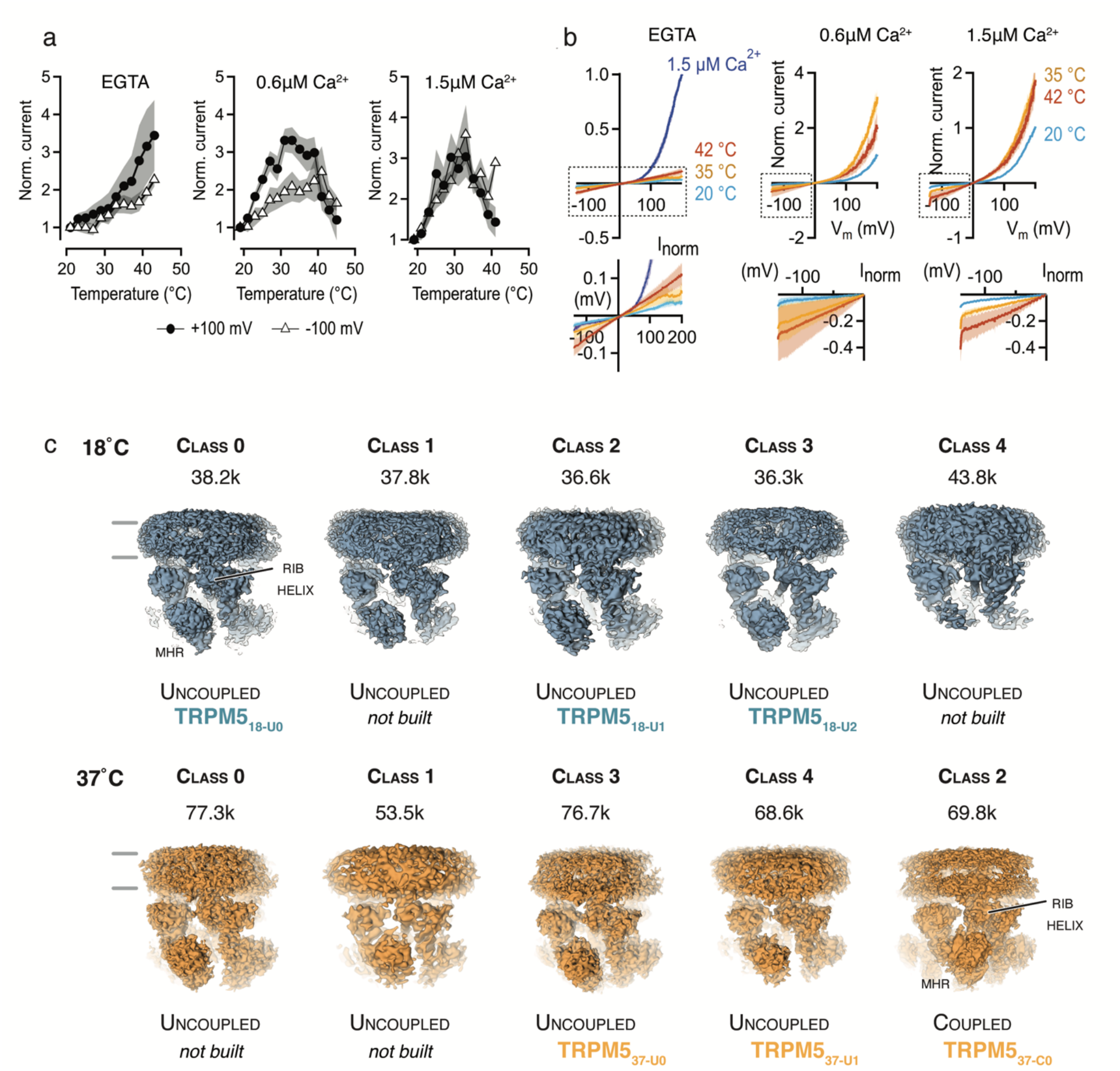
The effects of temperature on the rat TRPM5 channel. **a** Normalized current-temperature relations recorded from inside-out patches expressing WT rTRPM5 in the presence of EGTA and no Ca^2+^ (left), 0.6 (center), or 1.5 μM intracellular free Ca^2+^ (right). Currents were elicited by trains of voltage-ramps as in **b** delivered while temperature was increased from 20 °C to 45 °C. Currents at ± 100 mV were normalized to the current magnitude at 19-20 °C and shown as mean ± SEM (EGTA, n = 5; 0.6 μM Ca^2+^, n = 7; 1.5 μM Ca^2+^, n = 11). **b** Normalized current-voltage relations elicited by voltage ramps while temperature was increased in the presence of EGTA (left), 0.6 (center) or 1.5 μM intracellular Ca^2+^ (right). Current sweeps for each experiment were normalized to the initial ramp magnitude at 19-20 °C and +200 mV, and sweeps recorded at the same temperature across experiments were averaged. Data for only three temperatures are shown as mean ± SEM. For experiments in the absence of Ca^2+^ (EGTA), currents elicited by 1.5 μM intracellular Ca^2+^ were measured at the start of the experiment to ensure the presence of active TRPM5 channels in the patch and to normalize current-voltage relations measured in the absence of Ca^2+^ at higher temperatures. The bottom panel inserts show magnified views of the current-voltage relations on the top panel, as denoted by the dotted boxes. **c** Cryo-EM analysis of rat TRPM5 ensemble captured at 18 °C (blue) and 37 °C (gold) in the absence of Ca^2+^. Maps (shown at 0.08-0.1 contour) where cytoplasmic domains of individual protomers do not form contacts are labeled “uncoupled” and those where contacts between protomers are evident are labeled “coupled”.

Next, we set out to quantify the effects of warm temperature on Ca^2+^-dependent desensitization in rat TRPM5. We measured current time courses at 20 °C or 37 °C and quantified the rate of TRPM5 desensitization upon inside-out patch excision into bath solutions containing distinct concentrations of intracellular Ca^2+^ (Supplementary Data Fig. 2a-c). These data confirmed our previous observations^16^ that at 20 °C, the TRPM5 currents desensitized in a Ca^2+^-dependent manner with a *t_0.5_* of ∼ 3 minutes at 1.5 μM Ca^2+^ and ∼ 20 seconds at 61 μM Ca^2+^ (Supplementary Data Fig. 2a, c). Interestingly, at 37 °C channel desensitization was significantly accelerated at all Ca^2+^ concentrations, reaching a *t_0.5_* of ∼ 30 seconds at 1.5 μM Ca^2+^ and ∼10 seconds at 61 μM Ca^2+^ (Supplementary Data Fig. 2b, c). The similar rates of channel desensitization at 37 °C observed across a wide range of intracellular concentrations of Ca^2+^ indicate that temperature, like Ca^2+^ binding, can drive desensitization. However, unlike Ca^2+^, temperature does not directly activate TRPM5 channels in the absence of Ca^2+^.

### In the absence of Ca^2+^ MHR1/2 rotates around its internal axis

To visualize the modulatory effects of warm temperature on TRPM5 channels, we conducted cryo-EM studies. First, we wanted to determine the effect of warm temperature on TRPM5 channel structure in the absence of Ca^2+^. To this end, we expressed and purified rat TRPM5 from HEK293T GnTl^-^ cells in the presence of EGTA and exposed the purified protein to 18 °C or 37 °C prior to vitrification. In our data analysis we sought to understand how heat impacts the conformational landscape of TRPM5, and we therefore focused our analysis on identifying the main conformational states present in the ensemble rather than refining the highest resolution map (Supplementary Data Figs. 3-4 and Table 1). Models were built only for the maps that provided good density across the channel.

**Table 1.** Cryo-EM data collection, refinement and validation statistics.

|  | TRPM5<sub>18-U0/18C, Class 0</sub><br>(EMD-79721)<br>(PDB 39RM ) | TRPM5<sub>18C, Class 0, Focus Map</sub><br>(EMD-79723) | TRPM5<sub>18-U1/18C, Class 2</sub><br>(EMD-79775)<br>(PDB 39TD) | TRPM5<sub>18C, Class 2, Focus Map</sub><br>(EMD-79776) |
|---|---|---|---|---|
| **State** | Uncoupled (18-U0) |  | Uncoupled (18-U1) |  |
| **Data collection and processing** |  |  |  |  |
| Magnification | 81,000 | 81,000 | 81,000 | 81,000 |
| Voltage (kV) | 300 | 300 | 300 | 300 |
| Electron exposure (e–/Å<sup>2</sup>) | 55 | 55 | 55 | 55 |
| Defocus range (μm) | -1.0mm to -2.3 mm | -1.0mm to -2.3 mm | -1.0mm to -2.3 mm | -1.0mm to -2.3 mm |
| Pixel size (Å) | 1.0655 | 1.0655 | 1.0655 | 1.0655 |
| Symmetry imposed | C4 | C1 | C4 | C1 |
| Initial particle images (no.) | 3,943,172 | 3,943,172 | 3,943,172 | 3,943,172 |
| Final particle images (no.) | 38,018 | 152,072<br>(C4 symmetry expansion) | 34,973 | 139,892<br>(C4 symmetry expansion) |
| Map resolution (Å) | 4.52 | 3.98 | 5.64 | 4.42 |
| FSC threshold 0.143 | 0.143 | 0.143 | 0.143 | 0.143 |
| Map resolution range (min/median/max) (Å) | 3.78 / 8.96 / 56.5 | 3.27 / 5.41 / 40.58 | 2.24 / 10.70 / 40.34 | 4.14 / 5.97 /8.92 |
| **Refinement** |  |  |  |  |
| Initial model used (PDB code) | 8SLE | 8SLE | 8SLE | 8SLE |
| Map sharpening *B* factor (Å<sup>2</sup>) | -150.0 | -141.4 | -356.3 | -209.9 |
| Model composition |  |  |  |  |
| Non-hydrogen atoms | 22732 |  | 22300 |  |
| Protein residues | 3560 |  | 3496 |  |
| Ligands | 0 |  | 0 |  |
| *B* factors (Å<sup>2</sup>) |  |  |  |  |
| Protein | 215.50 |  | 179.11 |  |
| Ligand | - |  | - |  |
| R.m.s. deviations |  |  |  |  |
| Bond lengths (Å) | 0.003 |  | 0.002 |  |
| Bond angles (°) | 0.584 |  | 0.499 |  |
| Validation |  |  |  |  |
| MolProbity score | 1.52 |  | 1.43 |  |
| Clashscore | 5 |  | 5 |  |
| Poor rotamers (%) | 0 |  | 0 |  |
| Ramachandran plot |  |  |  |  |
| Favored (%) | 96 |  | 97 |  |
| Allowed (%) | 4 |  | 3 |  |
| Disallowed (%) | 0 |  | 0 |  |
|  | TRPM5<sub>18-U2/18C, Class 3</sub><br>(EMD-79804)<br>(PDB 39UL) | TRPM5<sub>18C Class 3, Focus Map</sub><br>(EMD-7808) | TRPM5<sub>37C-C0/37C, Class 2</sub><br>(EMD-79843)<br>(PDB 39WC) | TRPM5<sub>37C Class 2, Focus Map</sub><br>(EMD-79846) |
| **State** | Uncoupled (18-U2) |  | Coupled (37-C0) |  |
| **Data collection and processing** |  |  |  |  |
| Magnification | 81,000 | 81,000 | 81,000 | 81,000 |
| Voltage (kV) | 300 | 300 | 300 | 300 |
| Electron exposure (e–/Å<sup>2</sup>) | 55 | 55 | 55 | 55 |
| Defocus range (μm) | -1.0mm to -2.3 mm | -1.0mm to -2.3 mm | -1.0mm to -2.3 mm | -1.0mm to -2.3 mm |
| Pixel size (Å) | 1.0655 | 1.0655 | 1.0655 | 1.0655 |
| Symmetry imposed | C4 | C1 | C4 | C1 |
| Initial particle images (no.) | 3,943,172 | 3,943,172 | 7,024,432 | 7,024,432 |
| Final particle images (no.) | 36,077 | 144,308<br>(C4 symmetry expansion) | 69,838 | 279,352<br>(C4 symmetry expansion) |
| Map resolution (Å) | 4.77 | 4.2 | 4.10 | 3.71 |
| FSC threshold 0.143 | 0.143 | 0.143 | 0.143 | 0.143 |
| Map resolution range (Å) (min/median/max) | 2.25 / 9.54 / 49.96 | 3.78 / 5.94 / 9.41 | 3.52 / 7.22 / 58.10 | 3.07 / 5.34 / 39.03 |
| **Refinement** |  |  |  |  |
| Initial model used (PDB code) | 8SLE | 8SLE | 8SLE | 8SLE |
| Map sharpening *B* factor (Å<sup>2</sup>) | -197.5 | -158.6 | -163.5 | -108.4 |
| Model composition |  |  |  |  |
| Non-hydrogen atoms | 22364 |  | 22116 |  |
| Protein residues | 3493 |  | 3484 |  |
| Ligands | 0 |  | 0 |  |
| *B* factors (Å<sup>2</sup>) |  |  |  |  |
| Protein | -299.59 |  | -159.78 |  |
| Ligand | - |  | - |  |
| R.m.s. deviations |  |  |  |  |
| Bond lengths (Å) | 0.002 |  | 0.002 |  |
| Bond angles (°) | 0.541 |  | 0.495 |  |
| Validation |  |  |  |  |
| MolProbity score | 1.48 |  | 1.22 |  |
| Clashscore | 4 |  | 4 |  |
| Poor rotamers (%) | 0 |  | 0 |  |
| Ramachandran plot |  |  |  |  |
| Favored (%) | 96 |  | 98 |  |
| Allowed (%) | 4 |  | 2 |  |
| Disallowed (%) | 0 |  | 0 |  |
|  | TRPM5<sub>37-U0/37C, Class 3</sub><br>(EMD-79896)<br>(PDB 39YO) | TRPM5<sub>37C Class 3, Focus Map</sub><br>(EMD-79898) | TRPM5<sub>37-U1/37C, Class 4</sub><br>(EMD-79925)<br>(PDB 40AB) | TRPM5<sub>37C Class 4, Focus Map</sub><br>(EMD-79927) |
| **State** | Uncoupled (37-U0) |  | Uncoupled (37-U1) |  |
| **Data collection and processing** |  |  |  |  |
| Magnification | 81,000 | 81,000 | 81,000 | 81,000 |
| Voltage (kV) | 300 | 300 | 300 | 300 |
| Electron exposure (e–/Å<sup>2</sup>) | 55 | 55 | 55 | 55 |
| Defocus range (μm) | -1.0mm to -2.3 mm | -1.0mm to -2.3 mm | -1.0mm to -2.3 mm | -1.0mm to -2.3 mm |
| Pixel size (Å) | 1.0655 | 1.0655 | 1.0655 | 1.0655 |
| Symmetry imposed | C4 | C1 | C4 | C1 |
| Initial particle images (no.) | 7,024,432 | 7,024,432 | 7,024,432 | 7,024,432 |
| Final particle images (no.) | 76,695 | 306,780<br>(C4 symmetry expansion) | 68,515 | 274,060<br>(C4 symmetry expansion) |
| Map resolution (Å) | 4.40 | 4.09 | 4.57 | 4.29 |
| FSC threshold 0.143 | 0.143 | 0.143 | 0.143 | 0.143 |
| Map resolution range (Å) (min/median/max) | 3.68 / 7.61 / 50.21 | 3.38 / 5.17 / 31.59 | 3.97 / 8.10 / 15.64 | 3.77 / 5.46 / 8.02 |
| **Refinement** |  |  |  |  |
| Initial model used (PDB code) | 8SLE | 8SLE | 8SLE | 8SLE |
| Map sharpening *B* factor (Å<sup>2</sup>) | -186.8 | -185.8 | -216.3 | -192.9 |
| Model composition |  |  |  |  |
| Non-hydrogen atoms | 21428 |  | 20948 |  |
| Protein residues | 3420 |  | 3412 |  |
| Ligands | 0 |  | 0 |  |
| *B* factors (Å<sup>2</sup>) |  |  |  |  |
| Protein | 160.74 |  | 140.11 |  |
| Ligand | - |  | - |  |
| R.m.s. deviations |  |  |  |  |
| Bond lengths (Å) | 0.003 |  | 0.003 |  |
| Bond angles (°) | 0.588 |  | 0.615 |  |
| Validation |  |  |  |  |
| MolProbity score | 1.43 |  | 1.45 |  |
| Clashscore | 4 |  | 4 |  |
| Poor rotamers (%) | 0 |  | 0 |  |
| Ramachandran plot |  |  |  |  |
| Favored (%) | 97 |  |  |  |
| Allowed (%) | 3 |  |  |  |
| Disallowed (%) | 0 |  | 0 |  |
|  | TRPM5<sub>18CA-C0/18C-Ca, Class 0</sub><br>(EMD-79980<br>(PDB 40CP) | TRPM5<sub>18C-Ca, Class 0, Focus Map</sub><br>(EMD-79992) | TRPM5<sub>18CA-U0/18C-Ca, Class 1</sub><br>(EMD-90044)<br>(PDB 40ES) | TRPM5<sub>18C-Ca, Class 1, Focus Map</sub><br>(EMD-90045) |
| **State** | Coupled (18CA-C0) |  | Uncoupled (18CA-U0) |  |
| **Data collection and processing** |  |  |  |  |
| Magnification | 81,000 | 81,000 | 81,000 | 81,000 |
| Voltage (kV) | 300 | 300 | 300 | 300 |
| Electron exposure (e–/Å<sup>2</sup>) | 55 | 55 | 55 | 55 |
| Defocus range (μm) | -1.0mm to -2.3 mm | -1.0mm to -2.3 mm | -1.0mm to -2.3 mm | -1.0mm to -2.3 mm |
| Pixel size (Å) | 1.0655 | 1.0655 | 1.0655 | 1.0655 |
| Symmetry imposed | C4 | C1 | C4 | C1 |
| Initial particle images (no.) | 4,719,674 | 4,719,674 | 4,719,674 | 4,719,674 |
| Final particle images (no.) | 43,197 | 172,788 | 43,531 | 174,124 |
| Map resolution (Å) | 3.70 | 3.43 | 4.08 | 3.69 |
| FSC threshold 0.143 | 0.143 | 0.143 | 0.143 | 0.143 |
| Map resolution range (Å) (min/median/max) | 3.20 / 7.17 / 58.41 | 2.90 / 5.14 / 38.09 | 3.47 / 7.69 / 50.51 | 2.96 / 5.80 / 43.10 |
| **Refinement** |  |  |  |  |
| Initial model used (PDB code) | 8SLE | 8SLE | 8SLE | 8SLE |
| Map sharpening *B* factor (Å<sup>2</sup>) | -98.4 | -78.3 | -113.8 | -82.5 |
| Model composition |  |  |  |  |
| Non-hydrogen atoms | 23416 |  | 23384 |  |
| Protein residues | 3572 |  | 3572 |  |
| Ligands | 4 |  | 0 |  |
| *B* factors (Å<sup>2</sup>) |  |  |  |  |
| Protein | 122.54 |  | 160.06 |  |
| Ligand | 170.20 |  | - |  |
| R.m.s. deviations |  |  |  |  |
| Bond lengths (Å) | 0.004 |  | 0.003 |  |
| Bond angles (°) | 0.603 |  | 0.622 |  |
| Validation |  |  |  |  |
| MolProbity score | 1.43 |  |  |  |
| Clashscore | 4.40 |  | 6 |  |
| Poor rotamers (%) | 0 |  | 0 |  |
| Ramachandran plot |  |  |  |  |
| Favored (%) | 96.66 |  | 96 |  |
| Allowed (%) | 3.34 |  | 4 |  |
| Disallowed (%) | 0 |  | 0 |  |
|  | TRPM5<sub>18CA-U1/18C-Ca, Class 2</sub><br>(EMD-90044)<br>(PDB 40EW) | TRPM5<sub>18C-Ca, Class 2, Focus Map</sub><br>(EMD-90045) | TRPM5<sub>18CA-U2/18C-Ca, Class 3</sub><br>(EMD-90064)<br>(PDB 40FR) | TRPM5<sub>18C-Ca, Class 3, Focus Map</sub><br>(EMD-90065) |
| **State** | Uncoupled (18CA-U1) |  | Uncoupled (18CA-U2) |  |
| **Data collection and processing** |  |  |  |  |
| Magnification | 81,000 | 81,000 | 81,000 | 81,000 |
| Voltage (kV) | 300 | 300 | 300 | 300 |
| Electron exposure (e–/Å<sup>2</sup>) | 55 | 55 | 55 | 55 |
| Defocus range (μm) | -1.0mm to -2.3 mm | -1.0mm to -2.3 mm | -1.0mm to -2.3 mm | -1.0mm to -2.3 mm |
| Pixel size (Å) | 1.0655 | 1.0655 | 1.0655 | 1.0655 |
| Symmetry imposed | C4 | C1 | C4 | C1 |
| Initial particle images (no.) | 4,719,674 | 4,719,674 | 4,719,674 | 4,719,674 |
| Final particle images (no.) | 49,085 | 196,340<br>(C4 symmetry expansion) | 43,060 | 127,772<br>(C4 symmetry expansion) |
| Map resolution (Å) | 4.12 | 3.56 | 3.94 | 3.89 |
| FSC threshold 0.143 | 0.143 | 0.143 | 0.143 | 0.143 |
| Map resolution range (Å) (min/median/max) | 2.27 / 7.35 / 57.34 | 2.93 / 5.32 / 9.81 | 3.31 / 7.19 / 60.13 | 2.30 / 5.21 / 32.87 |
| **Refinement** |  |  |  |  |
| Initial model used (PDB code) | 8SLE | 8SLE | 8SLE | 8SLE |
| Map sharpening *B* factor (Å<sup>2</sup>) | -124.8 | -105.0 | -106.9 | -111.8 |
| Model composition |  |  |  |  |
| Non-hydrogen atoms | 23412 |  | 23380 |  |
| Protein residues | 3572 |  | 3540 |  |
| Ligands | 0 |  | 0 |  |
| *B* factors (Å<sup>2</sup>) |  |  |  |  |
| Protein | 112.48 |  | 95.49 |  |
| Ligand | - |  | - |  |
| R.m.s. deviations |  |  |  |  |
| Bond lengths (Å) | 0.002 |  | 0.003 |  |
| Bond angles (°) | 0.571 |  | 0.673 |  |
| Validation |  |  |  |  |
| MolProbity score | 1.69 |  | 1.55 |  |
| Clashscore | 7 |  | 6 |  |
| Poor rotamers (%) | 0 |  | 0 |  |
| Ramachandran plot |  |  |  |  |
| Favored (%) | 96 |  | 96 |  |
| Allowed (%) | 4 |  | 4 |  |
| Disallowed (%) | 0 |  | 0 |  |
|  | TRPM5<sub>18CA-U3/18C-Ca, Class 4</sub><br>(EMD-90010)<br>(PDB 40DJ) | TRPM5<sub>18C-Ca, Class 4, Focus Map</sub><br>(EMD-90011) | TRPM5<sub>37CA-C0/37C-Ca, Class 0</sub><br>(EMD-90100)<br>(PDB 40HF) | TRPM5<sub>37C-Ca, Class 0, Focus Map</sub><br>(EMD-90107) |
| **State** | Uncoupled (18CA-U3) |  | Coupled (37CA-C0) |  |
| **Data collection and processing** |  |  |  |  |
| Magnification | 81,000 | 81,000 | 81,000 | 81,000 |
| Voltage (kV) | 300 | 300 | 300 | 300 |
| Electron exposure (e–/Å<sup>2</sup>) | 55 | 55 | 55 | 55 |
| Defocus range (μm) | -1.0mm to -2.3 mm | -1.0mm to -2.3 mm | -1.0mm to -2.3 mm | -1.0mm to -2.3 mm |
| Pixel size (Å) | 1.0655 | 1.0655 | 1.0655 | 1.0655 |
| Symmetry imposed | C4 | C1 | C4 | C1 |
| Initial particle images (no.) | 4,719,674 | 4,719,674 | 4,449,937 | 4,449,937 |
| Final particle images (no.) | 36,701 | 146,804<br>(C4 symmetry expansion) | 29,124 | 116,496<br>(C4 symmetry expansion) |
| Map resolution (Å) | 4.15 | 3.74 | 3.61 | 3.32 |
| FSC threshold 0.143 | 0.143 | 0.143 | 0.143 | 0.143 |
| Map resolution range (Å) (min/median/max) | 3.60 / 7.73 / 13.57 | 3.10 / 5.68 / 38.87 | 3.26 / 7.53 / 56.03 | 2.83 / 4.69 / 46.79 |
| **Refinement** |  |  |  |  |
| Initial model used (PDB code) | 8SLE | 8SLE | 8SLE | 8SLE |
| Map sharpening *B* factor (Å<sup>2</sup>) | -116.2 | -91.3 | -83.4 | -94.2 |
| Model composition |  |  |  |  |
| Non-hydrogen atoms | 23516 |  | 23444 |  |
| Protein residues | 3568 |  | 3588 |  |
| Ligands | 4 |  | 8 |  |
| *B* factors (Å<sup>2</sup>) |  |  |  |  |
| Protein | 158.54 |  | 129.97 |  |
| Ligand | 199.25 |  | 142.95 |  |
| R.m.s. deviations |  |  |  |  |
| Bond lengths (Å) | 0.002 |  | 0.002 |  |
| Bond angles (°) | 0.566 |  | 0.554 |  |
| Validation |  |  |  |  |
| MolProbity score | 1.37 |  | 1.42 |  |
| Clashscore | 4.15 |  | 5 |  |
| Poor rotamers (%) | 0 |  | 0 |  |
| Ramachandran plot |  |  |  |  |
| Favored (%) | 97 |  | 97 |  |
| Allowed (%) | 3 |  | 3 |  |
| Disallowed (%) | 0 |  | 0 |  |
|  | TRPM5<sub>37CA-C1/37C-Ca, Class 1</sub><br>(EMD-90148)<br>(PDB 40IM) | TRPM5<sub>37C-Ca, Class 1, Focus Map</sub><br>(EMD-90149) | TRPM5<sub>37CA-U0/ 37C-Ca, Class 2</sub><br>(EMD-90155)<br>(PDB 40IY) | TRPM5<sub>37C-Ca, Class 2, Focus Map</sub><br>(EMD-90156) |
| **State** | Coupled (37CA-C1) |  | Uncoupled (37CA-U0) |  |
| **Data collection and processing** |  |  |  |  |
| Magnification | 81,000 | 81,000 | 81,000 | 81,000 |
| Voltage (kV) | 300 | 300 | 300 | 300 |
| Electron exposure (e–/Å<sup>2</sup>) | 55 | 55 | 55 | 55 |
| Defocus range (μm) | -1.0mm to -2.3 mm | -1.0mm to -2.3 mm | -1.0mm to -2.3 mm | -1.0mm to -2.3 mm |
| Pixel size (Å) | 1.0655 | 1.0655 | 1.0655 | 1.0655 |
| Symmetry imposed | C4 | C1 | C4 | C1 |
| Initial particle images (no.) | 4,449,937 | 4,449,937 | 4,449,937 | 4,449,937 |
| Final particle images (no.) | 34,250 | 137,000<br>(C4 symmetry expansion) | 31,489 | 125,956<br>(C4 symmetry expansion) |
| Map resolution (Å) | 4.62 | 4.15 | 4.78 | 4.06 |
| FSC threshold 0.143 | 0.143 | 0.143 | 0.143 | 0.143 |
| Map resolution range (Å) (min/median/max) | 2.26 / 8.09 / 59.91 | 3.52 / 5.61 / 8.63 | 2.25 / 7.89 / 44.90 | 3.35 / 5.46 / 9.73 |
| **Refinement** |  |  |  |  |
| Initial model used (PDB code) | 8SLE | 8SLE | 8SLE | 8SLE |
| Map sharpening *B* factor (Å<sup>2</sup>) | -178.7 | -152.7 | -192.5 | -140.1 |
| Model composition |  |  |  |  |
| Non-hydrogen atoms | 21844 |  | 21896 |  |
| Protein residues | 3525 |  | 3532 |  |
| Ligands | 8 |  | 8 |  |
| *B* factors (Å<sup>2</sup>) |  |  |  |  |
| Protein | 185.13 |  | 208.01 |  |
| Ligand | 184.04 |  | 240.36 |  |
| R.m.s. deviations |  |  |  |  |
| Bond lengths (Å) | 0.004 |  | 0.003 |  |
| Bond angles (°) | 0.678 |  | 0.615 |  |
| Validation |  |  |  |  |
| MolProbity score | 1.35 |  | 1.62 |  |
| Clashscore | 4 |  | 5 |  |
| Poor rotamers (%) | 0 |  | 0 |  |
| Ramachandran plot |  |  |  |  |
| Favored (%) | 97 |  | 95 |  |
| Allowed (%) | 3 |  | 5 |  |
| Disallowed (%) | 0 |  | 0 |  |
|  | TRPM5<sub>37CA-U1/37C-Ca, Class 3</sub><br>(EMD-90166)<br>(PDB 40JQ) | TRPM5<sub>37C-Ca, Class 3, Focus Map</sub><br>(EMD-90167) |  |  |
| **State** | Uncoupled (37CA-U1) |  |  |  |
| **Data collection and processing** |  |  |  |  |
| Magnification | 81,000 | 81,000 |  |  |
| Voltage (kV) | 300 | 300 |  |  |
| Electron exposure (e–/Å<sup>2</sup>) | 55 | 55 |  |  |
| Defocus range (μm) | -1.0mm to -2.3 mm | -1.0mm to -2.3 mm |  |  |
| Pixel size (Å) | 1.0655 | 1.0655 |  |  |
| Symmetry imposed | C4 | C1 |  |  |
| Initial particle images (no.) | 4,449,937 | 4,449,937 |  |  |
| Final particle images (no.) | 31,943 | 127,772<br>(C4 symmetry expansion) |  |  |
| Map resolution (Å) | 4.44 | 3.89 |  |  |
| FSC threshold 0.143 | 0.143 | 0.143 |  |  |
| Map resolution range (Å) (min/median/max) | 3.86 / 7.84 / 51.91 | 3.22 / 5.62 / 10.79 |  |  |
| **Refinement** |  |  |  |  |
| Initial model used (PDB code) | 8SLE | 8SLE |  |  |
| Map sharpening *B* factor (Å<sup>2</sup>) | -152.1 | -111.8 |  |  |
| Model composition |  |  |  |  |
| Non-hydrogen atoms | 21864 |  |  |  |
| Protein residues | 3524 |  |  |  |
| Ligands | 8 |  |  |  |
| *B* factors (Å<sup>2</sup>) |  |  |  |  |
| Protein | 239.44 |  |  |  |
| Ligand | 250.39 |  |  |  |
| R.m.s. deviations |  |  |  |  |
| Bond lengths (Å) | 0.005 |  |  |  |
| Bond angles (°) | 0.686 |  |  |  |
| Validation |  |  |  |  |
| MolProbity score | 1.63 |  |  |  |
| Clashscore | 6.50 |  |  |  |
| Poor rotamers (%) | 0 |  |  |  |
| Ramachandran plot |  |  |  |  |
| Favored (%) | 96 |  |  |  |
| Allowed (%) | 4 |  |  |  |
| Disallowed (%) | 0 |  |  |  |

In the absence of Ca^2+^ at 18 °C, we were able to identify five distinct populations of TRPM5, and we were able to build models for three of them (Fig. 1c). Similar to our previous findings^16^, the cytoplasmic domains of TRPM5 exhibit a large degree of conformational flexibility in the absence of Ca^2+^ and in some reconstructions their movements do not appear to be concerted, resulting in loss of density coverage in maps with imposed C4 symmetry^16^. In all five classes there is a lack of interactions between the cytoplasmic domains of neighboring protomers. We term this type of conformation “uncoupled”. At 37 °C most of the ensemble also adopts an uncoupled conformation in the absence of Ca^2+^ (Fig. 1c). However, there is a population which comprises ∼20% of particles that adopts a “coupled” conformation, where the MHR domains of one protomer form tight interactions with the rib helix and MHR domains of the neighboring protomer (Fig. 1c).

In the absence of Ca^2+^, all channels – coupled and uncoupled – adopt a non-conducting pore conformation, with Cα-Cα distances between diametrically opposing pore-facing I974 residues measuring 12-14 Å (Supplementary Data Fig. 5a-b). Interestingly, in the structures captured at 37 °C the S6 possesses a π-helix, while the S6 in the ones captured at 18 °C is α-helical. The π-helix induces a slight bend at the top of S6, which results in a tilt of the pore helix (Supplementary Data Fig. 5c). The α-to-π transition appears in both coupled and uncoupled conformations at 37 °C and is therefore likely not linked to the conformational state of the cytoplasmic domains but could instead be a local effect of the warmer temperature.

In the uncoupled conformations obtained at 18 °C and 37 °C the distances between the protomers at the cytoplasmic side of the channel differ. Even so, a comparison of all the uncoupled conformations obtained at 18 °C and 37 °C (Supplementary Data Fig. 6a) shows that regardless of the temperature at which they were obtained, they sample a similar conformational space. A comparison of the uncoupled conformations reveals that in all these structures the transmembrane (TM) domains along with MHR3 and MHR4 adopt very similar conformations (Supplementary Data Fig. 6a-b), but their MHR1/2 domains diverge. Namely, the MHR1/2 domains undergo a small rotation around the central β sheet axis (Supplementary Data Fig. 6c), which results in the domain being either closer to the neighboring protomer or further from it (Fig. 1c, Supplementary Data Fig. 6a). This indicates that, in the absence of Ca^2+^, MHR1/2 can freely undergo small rotations regardless of temperature. Indeed, some of the uncoupled conformations obtained at 18°C and 37 °C are nearly identical (e.g., TRPM5_18-U0_ and TRPM5_37-U1_, R.M.S.D. ∼ 1Å, Supplementary Data Fig. 6d-e). Importantly, the MHR1/2 rotations in these uncoupled states are disengaged from the pore, as the extent of MHR1/2 rotation does not affect the conformation of the TM domains (RMSD of < 2 Å, Supplementary Data Fig. 5a).

### Warm temperature primes channels for opening by promoting cytoplasmic inter-protomer interfaces

We next took a closer at the coupled conformation (TRPM5_37-C0_) obtained at 37 °C. As discussed in the previous section, the pore of TRPM5_37-C0_ adopts a non-conducting conformation, like all coupled and uncoupled conformations captured at both 18 °C or 37 °C in the absence of Ca^2+^ (Supplementary Data Fig. 5b), which is consistent with our observation that stimulation of TRPM5 channels with heat is not sufficient for activation (Fig. 1a-b). However, the conformation of TRPM5_37-C0_ contains some significant differences to the uncoupled structures. Coupling compacts the length of the channel, which in TRPM5_37-C0_ measures 127 Å from the top of the S2 (G762) to the tip of the neighboring MHR1/2 (E297) compared to 132 Å in the uncoupled TRPM5_18-U0_ (Fig. 2a). An alignment of the coupled TRPM5_37-C0_ and the uncoupled TRPM5_18-U0_ reveals that coupling and the compaction of channel length is caused by a 10° rotation of the MHR1/2 domain around its central beta sheet axis (Fig. 2b). This movement appears to be the same as the rotation that we observed in the uncoupled conformations, only it is significantly larger. The rotation brings the MHR1/2 within interaction distance of the rib helix and the MHR4 of the neighboring protomer, shrinking the distance between S127 in MHR1/2 and S590 in the neighboring MHR4 from 19 Å in the uncoupled TRPM5_18-U0_ to 9Å in coupled TRPM5_37-C0_ (measured Cα-Cα, Fig. 2c-d). For simplicity, we will refer to the MHR1/2 – rib helix – MHR4 interface as the “rib helix interface” in future text.

**Fig. 2.**
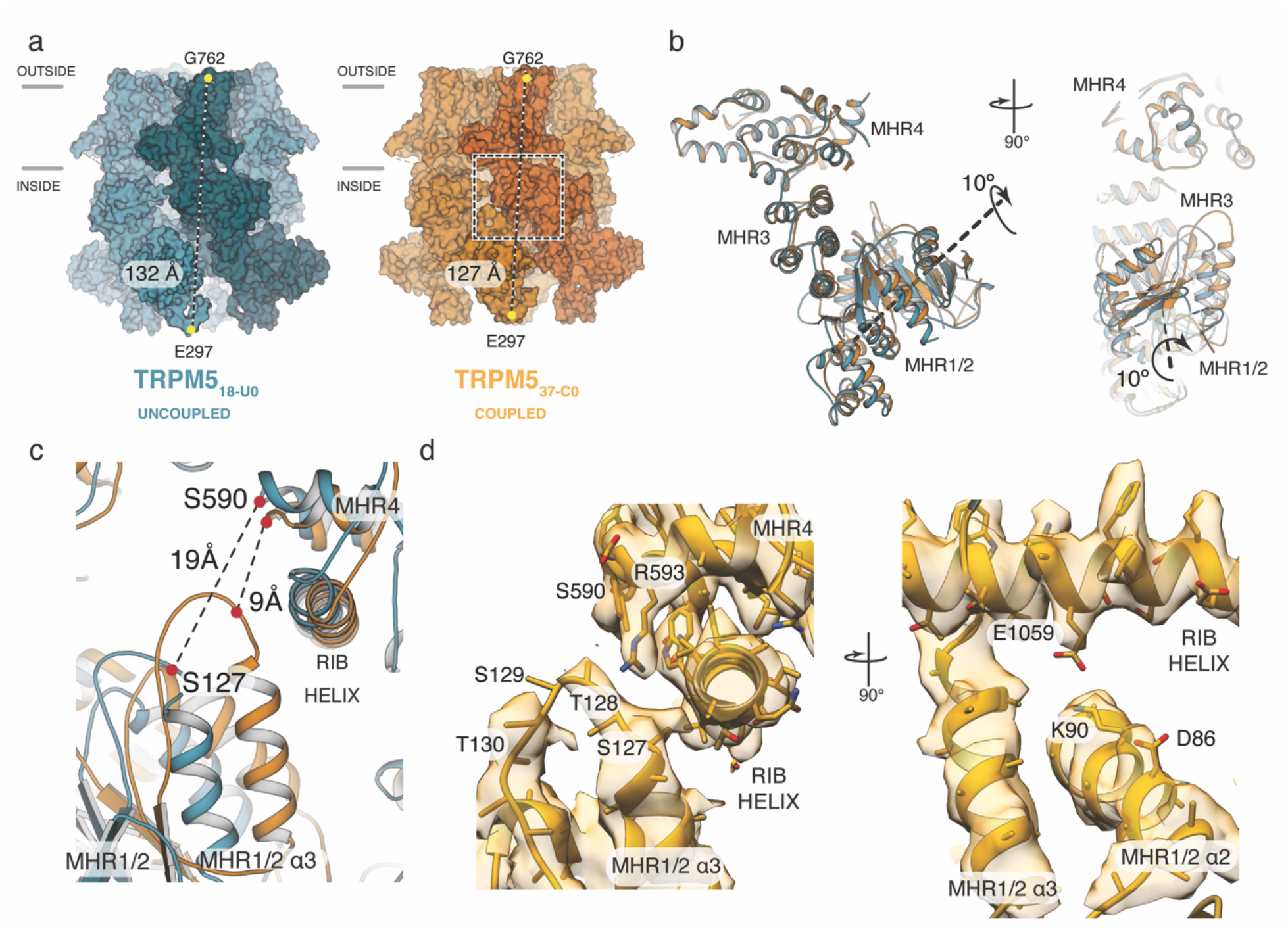
The effects of warm temperature on the TRPM5 structure and inter-protomer coupling. **a** Comparison of an uncoupled TRPM5 conformation captured in the absence of Ca^2+^ at 18 °C (TRPM5_18-U0_, shown in surface representation and colored in teal) and a coupled TRPM5 conformation captured in the absence of Ca^2+^ at 37 °C (TRPM5_37-C0_, shown in surface representation and colored in gold). Coupling is associated with contraction of the length of the channel, as measured from the Cα of G762, located in S2 in the VSLD, to the Cα of E297 in the MHR1/2. The residues are indicated with yellow dots, and the distance is marked with a dashed line. **b** Overlay of the MHR domains of TRPM5_18-U0_ (teal) and TRPM5_37-C0_ (gold). The contraction and coupling are both the result of a 10° rotation of the MHR1/2 domain around its central axis. **c** A close-up of the TRPM5_18-U0_ (teal) and TRPM5_37-C0_ (gold) overlay at the rib helix interface. In TRPM5_37-C0_, MHR1/2 rotation leads to formation of the rib helix interface. **d** A close-up of the interactions at the TRPM5_37-C0_ rib helix interface. The loop following the MHR1/2 helix α3 (residues S127, T128, S129, and T130) come into close contact with MHR4 residues S590 and R593. In addition, MHR1/2 helices α2 and α3 come into close contact with the rib helix. The TRPM5_37-C0_ model is shown in cartoon representation, and the density map (gold) is contoured at 0.1 for MHR1/2 and 0.15 for MHR4 and the rib helix. The interface residues are shown in stick representation.

We hypothesized that proximity between the MHR1/2 and the rib helix interface, and by extension the coupled conformation, is a prerequisite for channel opening. To test this proposition, we substituted T128 and S590 (Fig. 3a) with cysteines and measured the functional effect of stabilizing the rib helix interface by promoting the crosslinking of the two substituted cysteines using H_2_O_2_ as an oxidizing agent. We made the surprising observation that excised patches expressing the T128C-S590C mutant had outwardly rectifying baseline currents in the absence of Ca^2+^ (Fig. 3c), which were likely caused by the activity of TRPM5 channels with spontaneously formed disulfides at the rib helix interface. Consistent with this interpretation, the outwardly rectifying currents recorded in the absence of Ca^2+^ were further increased by exposure of patches to H_2_O_2_ (Fig. 3b-d), indicating that disulfide formation between T128C and S590C allows depolarization to activate TRPM5 channels at room temperature in the absence of Ca^2+^. Exposure to H_2_O_2_ enhanced the current magnitude elicited by 0.6 μM Ca^2+^ even at a negative voltage at which no WT TRPM5 activation would be expected for this Ca^2+^ concentration, suggesting that the cysteine crosslink also facilitates Ca^2+^-dependent channel activation (Fig. 3b-d). Consistent with this hypothesis, reversal of the disulfide bond formation by treatment with DTT caused a reduction in the current in the absence and presence of Ca^2+^. Subsequent re-exposure to H_2_O_2_ caused currents to noticeably increase (Fig. 3b-d), although this was not statistically significant likely because at this point in the experiment a considerable fraction of TRPM5 channels has already undergone desensitization. Indeed, currents in the presence of a fully activating concentration of Ca^2+^ (25 μM) that were recorded throughout the duration of the experiment showed a progressive decrease in magnitude consistent with robust channel desensitization occurring during the experiment. Importantly, WT TRPM5 channels without the substituted cysteines at positions 128 and 590 showed no outwardly rectifying currents in the absence of Ca^2+^, and exposure to H_2_O_2_ or DTT had no effect on the currents in addition to the progressive desensitization observed over the course of the experiment (Fig. 3b-d). Overall, these results show that stabilizing the rib helix interface by cysteine crosslinking allows channels to activate in the absence of Ca^2+^ and potentiates currents in the presence of Ca^2+^. It is also important to note that crosslinking did not permanently lock channels in an open state, because H_2_O_2_-treated channels still showed voltage- and Ca^2+^-dependent gating (Fig. 3b, c) and pronounced desensitization (Fig. 3b, d, e), indicating that crosslinked channels can still enter closed or desensitized states. Although H_2_O_2_-treatmeant in the T128C-S590C mutant noticeably slowed channel desensitization, this was not statistically significant (Fig. 3e).

**Fig. 3.**
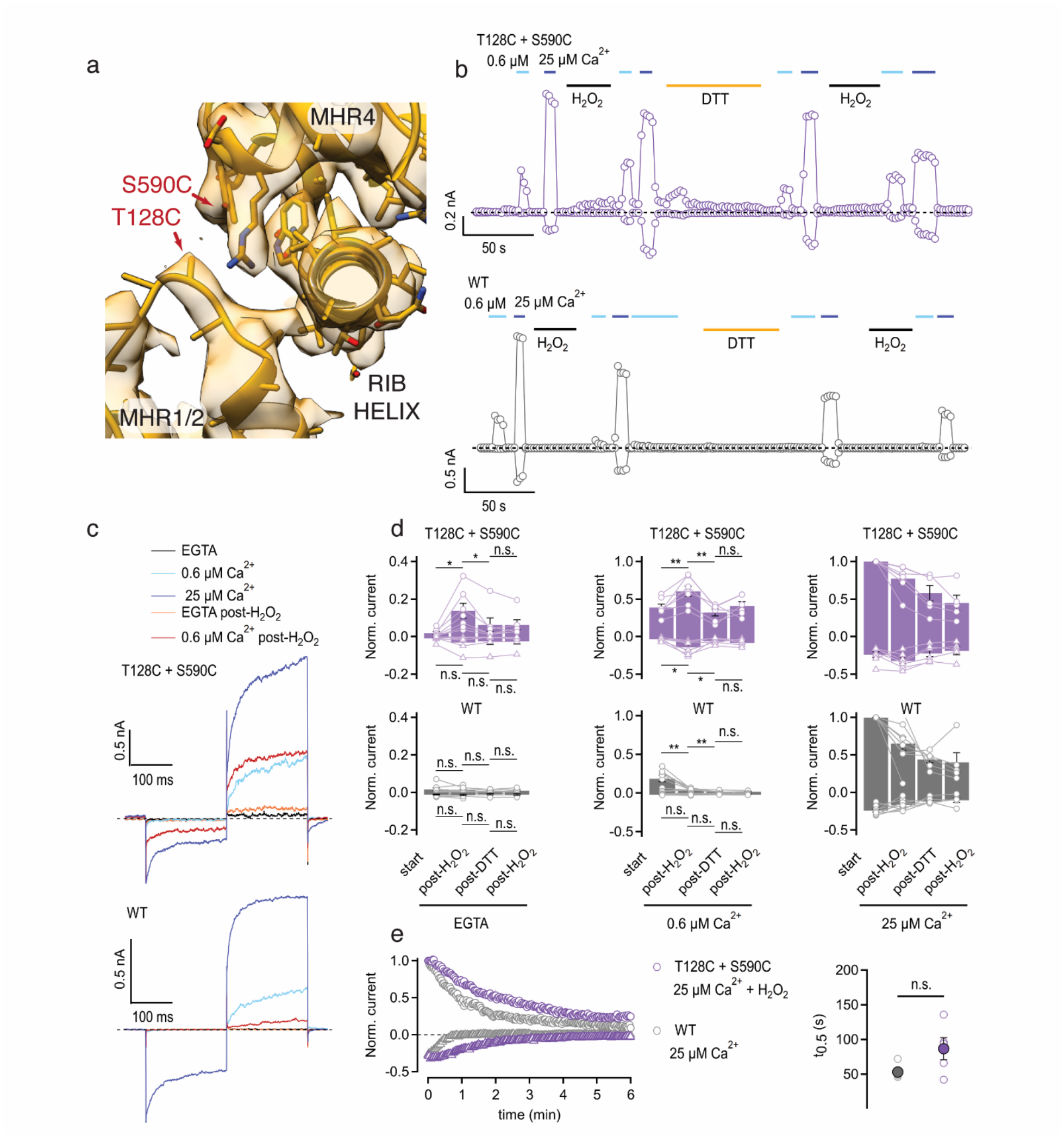
Cysteine-crosslinking within the rib helix interface enables TRPM5 opening in the absence of Ca^2+^. **a** Close-up view of the rib helix interface that forms only in the coupled conformation between the MHR1/2 of one protomer, and MHR4 and the rib helix of the neighboring protomer. Cysteines were substituted into positions T128 and S590. The model is shown in cartoon and stick representation, and the density map (gold) is contoured at 0.1 for MHR1/2 and 0.15 for MHR4 and the rib helix. **b** Representative current time courses in inside-out patches obtained from cells expressing cysteine-substituted rTRPM5 T128C + S590C channels (top) or WT rTRPM5 (bottom). Recordings were started in Ca^2+^-free solution (5 mM EGTA), followed by exposure to solutions supplemented with 0.6 μM Ca^2+^ (light blue), 25 μM Ca^2+^ (blue), 40 mM H_2_O_2_, or 20 mM DTT, as indicated by the horizontal lines. Currents were elicited by a train of pulses to ± 140 mV. The symbols denote the mean steady-state current at the end of each pulse to -140 mV (triangles) or +140 mV (circles). The dashed line denotes the zero-current level. **c** Representative current traces from the experiments in **b** recorded under relevant conditions. **d** Group data from experiments as in **b**. Data was normalized to the peak current magnitude recorded at +140 mV during the first exposure to 25 μM Ca^2+^. Normalized currents recorded in the presence of EGTA (left), 0.6 μM Ca^2+^ (middle) and 25 μM Ca^2+^ (right) are compared at distinct time-points of the experiment: before exposure to H_2_O_2_, after the first exposure to H_2_O_2_, after DTT, and after a second exposure to H_2_O_2_. Open symbols are data from individual experiments, and bars are the mean ± SEM (T128C + S590C, n = 7; WT, n = 9). Two-tailed, paired t-tests were used to compare responses between consecutive experimental conditions, where asterisks denote statistical significance (* for p < 0.05; ** for p < 0.01; n.s. for p > 0.05). **e** Time-course of current desensitization at room temperature in the presence of 25 μM Ca^2+^ for WT (gray) or T128C + S590C channels exposed to H_2_O_2_ (purple), recorded at +140 mV (circles) or -140 mV (triangles). Data are shown as mean ± SEM (n = 5). The right panel insert shows the t_0.5_ of desensitization from these experiments, which was not statistically significant between WT and mutant channels (p = 0.076).

In summary, our data shows that the conformational heterogeneity in the absence of Ca^2+^ is caused by rotation of MHR1/2 around its central beta sheet axis. This rotation is not linked to changes in the TM domains, as their conformation remains the same regardless of the extent of MHR1/2 rotation. We also find that at warm temperatures MHR1/2 can rotate sufficiently to form interactions with the neighboring protomer and establish the rib helix interface which primes channels for opening. Direct crosslinking at the rib helix interface allows channels to activate in the absence of Ca^2+^ at depolarizing voltages. We also find that crosslinking at the rib helix interface does not prevent channel closure or desensitization.

### The synergistic effects of Ca^2+^ and temperature on TRPM5

Next, we set out to determine the impact of temperature when TRPM5 channels are Ca^2+^-bound. To this end we determined the structures of rat TRPM5 in the presence of Ca^2+^ at 18 °C and 37 °C (Fig. 4a, Supplementary Data Figs. 7 and 8, and Table 1). Our processing resulted in 5 distinct conformations of rat TRPM5 in the presence of Ca^2+^ at 18 °C (TRPM5_18CA_) and 4 conformations of TRPM5 in the presence of Ca^2+^ at 37 °C (TRPM5_37CA_). At 18 °C, only TRPM5_18CA-C0_ adopted a coupled conformation while the remaining classes were uncoupled (TRPM5_18CA-U0-U3_) and differed in the distances between the protomers at the rib helix interface (Fig. 4a). By contrast, at 37 °C two classes, TRPM5_37CA-C0_ and TRPM5_37CA-C1_, representing ∼50% of particles, adopted coupled conformations (Fig. 4a). We first analyzed the data obtained at 18 °C to dissect the conformational changes driven by Ca^2+^ binding.

**Fig. 4.**
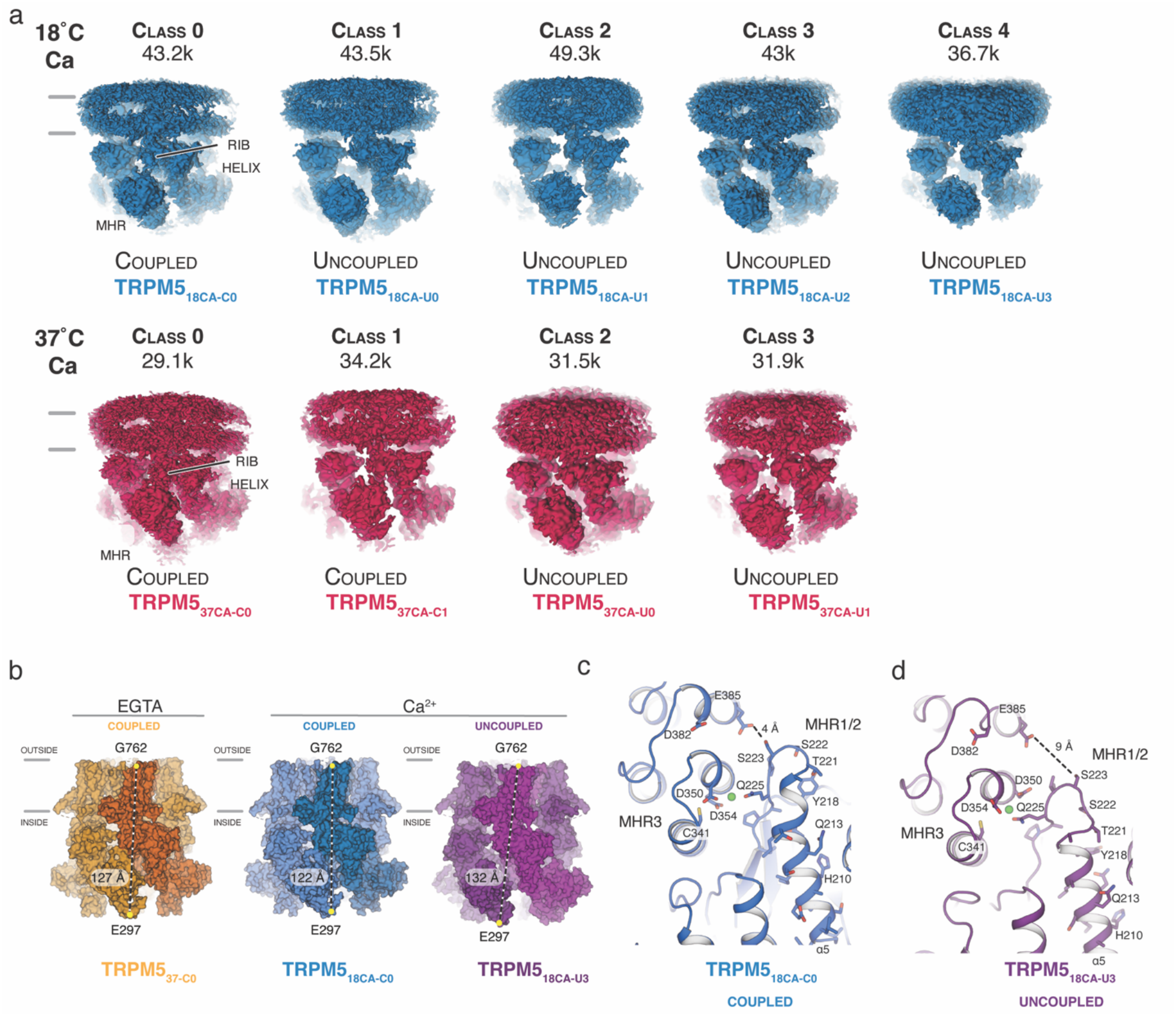
Samples at cold and warm temperatures have distinct Ca occupancy. **a** Cryo-EM analysis of rat TRPM5 ensemble captured at 18 °C (blue) and 37 °C (gold) in the presence of 2 mM Ca^2+^. Maps where cytoplasmic domains of individual protomers do not form contacts are labeled “uncoupled” and those where contacts between protomers are evident are labeled “coupled”. **b** Channel dimensions in a coupled conformation in the absence of Ca^2+^ (TRPM5_37-C0_, gold), coupled conformation when only the cytoplasmic site is occupied (TRPM5_18CA-C0_, marine blue) and an uncoupled conformation when the cytoplasmic site is occupied (TRPM5_18CA-U3,_ purple). The structures are shown in surface representation. The length is measured from Cα G762 to Cα of E297. The width is measured from Cα-Cα of G762 residues from opposing protomers. The location of the residues is indicated with yellow circles. The distances are shown in dashes. **c-d** Close-up of the cytoplasmic Ca^2+^ binding site in TRPM5_18CA-C0_ (**c**) and TRPM5_18CA-U3_ (**d**). The distance between S223 in the MHR1/2 loop and E385 in MHR3 are shown as dashes.

### Ca^2+^ binding at the cytoplasmic site facilitates formation of the rib helix interface through rotation of the MHR1/2

TRPM5 has two Ca^2+^ binding sites: one in the VSLD domain, made up of residues E810, D781, N807, and Q784, and one in the cytoplasmic domain – at the interface between MHR1/2 and MHR3, made up of residues Q225, D350, D353, E354, and C341^16,17^ (Supplementary Data Fig. 1). In all conformations obtained at 18 °C in the presence of Ca^2+^ the VSLD site is either unoccupied or has low occupancy that results in weak density (Supplementary Data Fig. 9) and the pores adopt non-conducting conformations (Supplementary Data Fig. 10). In this ensemble, the cytoplasmic site is occupied only in the coupled TRPM5_18CA-C0_ and the uncoupled TRPM5_18CA-U3._ In the other three uncoupled conformations, TRPM5_18CA-U0,_ TRPM5_18CA-U1,_ and TRPM5_18CA-U2_, both the VSLD and the cytoplasmic sites are unoccupied (Supplementary Data Fig. 9). Because Ca^2+^ is not bound to these three structures we excluded them from analysis. The TRPM5_18CA-U3_ adopts an uncoupled conformation which falls in the same conformational space as the Ca^2+^ free uncoupled conformations captured at 18 °C and 37 °C (Supplementary Data Fig. 11c).

Strikingly, the coupled TRPM5_18CA-C0,_ where the cytoplasmic Ca^2+^ site is occupied, is very similar to the coupled Ca^2+^-free TRPM5_37-C0_ conformation observed at 37 °C (Supplementary Data Fig. 11a). Their transmembrane domains adopt almost identical, non-conducting, conformations; bar the presence of a π-helical turn in the pore lining S6 helices of TRPM5_37-C0_ that is not observed in any of the structures determined at 18 °C (R.M.S.D < 1 Å, Supplementary Data Figs. 10-11a). In the cytoplasmic domains, we observe a small local conformational change in MHR1/2 upon Ca^2+^-binding which compacts it (measured from Cα of A113 to Cα of E297) by 5 Å compared to the Ca^2+^-free state (Supplementary Data Fig. 11b) and results in a slightly more compact TRPM5_18CA-C0_ compared to the Ca^2+^-free TRPM5_37-C0_ (Fig. 4b and Supplementary Data Fig. 11a). Together, these observations suggest that Ca^2+^ binding to the cytoplasmic domain – like warm temperature – facilitates the formation of the rib helix interface. However, on its own, the presence of the rib helix interface does not appear sufficient to induce conformational changes in the transmembrane domain.

Intriguingly, in the coupled TRPM5_18CA-C0_ we observe local changes around the intracellular Ca^2+^ binding site. In this state, the MHR1/2 residue S223 helix α5 and the MHR3 residue E385 are within interaction distance (Fig. 4c, d). However, in the uncoupled states (both Ca^2+^ free and TRPM5_18CA-U3_ where the cytoplasmic Ca^2+^ site is occupied) these residues are not close enough to interact (Supplementary Data Fig. 11d). This prompted us to consider if these tighter interactions between MHR1/2 and MHR3 might be either facilitating channel activation or preventing desensitization. To probe this hypothesis, we introduced mutations D382A and E385A into MHR3, and we also introduced a triple T221A/S222A/S223A mutant into the MHR1/2 loop. We then measured the Ca^2+^-dependence of channel activation and desensitization of the mutants compared to the wild-type channel. The mutants did not have an appreciable effect on Ca^2+^- and voltage-dependent channel activation (Supplementary Data Fig. 11e). By contrast, at high Ca^2+^ concentration (25 μM) all mutants led to a faster desensitization than WT (Supplementary Data Fig. 11f-g). However, the effect was modest and only statistically significant in D382A and T221A/S222A/S223A channels (Supplementary Data Fig. 11g). Because of the modest effect of these mutations on channel function, we conclude that the observed interactions between MHR1/2 and MHR3 in the coupled states likely only play a minor role in channel desensitization and no role in Ca^2+^-dependent activation.

### The role of temperature and Ca^2+^ in coupling at the rib helix interface

Next, we analyzed our structural data collected at 37 °C in the presence of Ca^2+^. In this ensemble, both the VSLD and cytoplasmic Ca^2+^ binding sites in all four structures are fully occupied (Supplementary Data Fig. 12), but the TRPM5 channel samples both coupled and uncoupled conformations (Fig. 5a). In addition, all channels in the ensemble adopt a non-conducting conformation (Supplementary Data Fig. 10). Interestingly, the pores of all structures of TRPM5 in the presence of Ca^2+^ obtained at 37 °C possess a π-helical turn that is not evident in structures obtained at 18 °C (Supplementary Data Fig. 10). Because we observe the same trend in the absence of Ca^2+^ (Supplementary Data Fig. 5) we do not believe the formation of the π helix is related to Ca^2+^ binding, but it seems likely that its presence is favored at warmer temperatures.

**Fig. 5.**
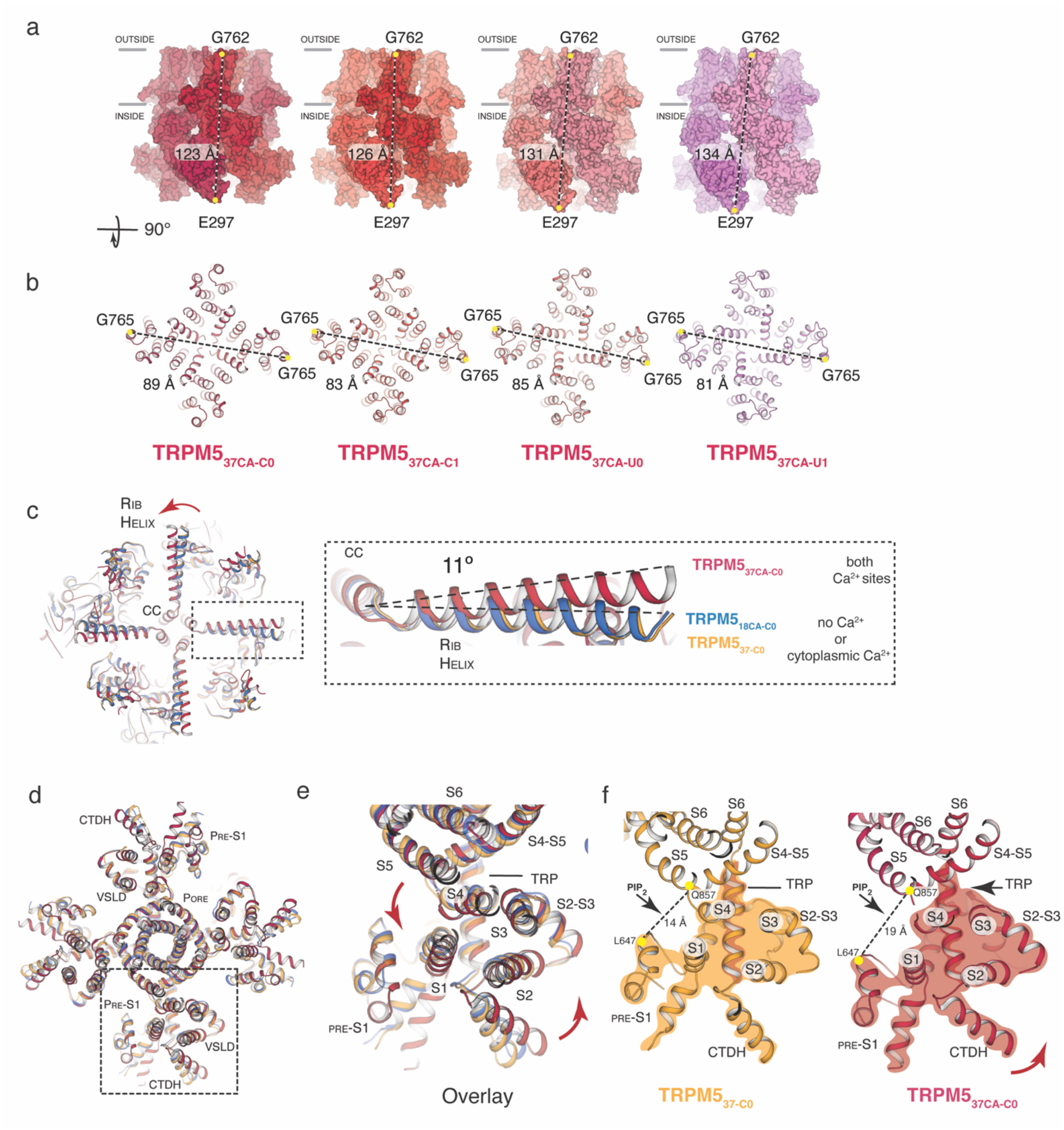
Structural transitions in the TRPM5_37CA_ ensemble a-b. Compaction of channel length (**a**) coincides with widening of the TM domains (**b**) . The length is measured from Cα G762 to Cα of E297. The width is measured from Cα-Cα of G762 residues from opposing protomers. The structures are shown in surface representation. The location of the residues is indicated with yellow circles. The distances are shown in dashes. **c** Overlay of single protomers of structures from the coupled and fully Ca^2+^-bound TRPM5_37CA-C0_, the coupled TRPM5_18CA-C0_ with Ca^2+^ bound only to the cytoplasmic site, and the coupled Ca^2+^-free TRPM5_37-C0_ (gold). The diverging regions, coiled coil (CC) and the pore, are indicated with a box. The VSLD bundle (pre-S1, TRP domain, CTD-helix (CTDH)) rotates with the cytoplasmic domains around the coiled coil axis. **d** The rotation of TRPM5_37CA_C0_ compared to the coupled Ca^2+^-free TRPM5_37-C0_ (gold) viewed from the extracellular space. For ease of viewing, the TM domains have been removed. A close-up of the rib-helix rotation is shown in the inset box. **e** Top view of the VSLD bundle and the pore domain. The rotation of the VSLD bundle controls the position of the pore domain. **f** Side-by-side comparison of the VSLD bundle and the pore domain in TRPM5_37-C0_ (gold) and TRPM5_37CA-C0_ (red). Rotation of the VSLD bundle induces a TRP-domain pivot which pulls on the pore domain. The rotation of the VSLD is also evident in the widening of the putative TRPM5 PIP_2_ binding site (arrow). Here we observe increased distance between the pre-S1 and the neighboring S4-S5 (measured from Cα L647 to Cα of Q857, indicated with yellow spheres. Distance is shown in dashes).

To identify conformational changes associated with full Ca^2+^-occupancy of the channel we took a closer look at the TRPM5_37CA_ ensemble. As observed before, coupling leads to compacting of the channel length as the MHR1/2 lifts toward the rib helix to form the rib helix interface (Fig. 5a). However, unlike in the previous conditions which were obtained either completely without Ca^2+^ or with an unoccupied VSLD Ca^2+^ binding site, the decrease in channel length now coincides with widening of the transmembrane domains. Indeed, the most coupled conformation TRPM5_37CA-C0_ is 11 Å shorter in length and 8 Å wider across the TMs (measured Cα-Cα of G765 residues of opposing protomers, Fig. 5b) than the uncoupled TRPM5_37CA-U3_ is (Fig. 5a). This suggests that Ca^2+^ binding at the VLSD site might be important for coupling the cytoplasmic domains with the TM domain.

To understand the mechanism by which Ca^2+^-occupancy of the VSLD site contributes to the engagement between the cytoplasmic and TM domains, we overlaid the coupled, fully Ca^2+^-bound TRPM5_37CA-C0_ structure with structures that are coupled and either have a Ca^2+^ bound only at the cytoplasmic site (TRPM5_18CA-C0_) or are Ca^2+^ free (TRPM5_37-C0_) (Fig. 5c). This comparison reveals several conformational changes that occur only when both Ca^2+^ sites are occupied. First, we observe an 11° counterclockwise rotation of the cytoplasmic assembly around the CC-rib helix axis (Fig. 5c) which occurs in concert with a rotation of the VSLD bundle (here defined as pre-S1, VSLD, the TRP domain, and the CTDH (Fig. 5d-f). A closer look shows that the rotation of the VSLD bundle results in a conformational change in the TRP domain (Fig. 5f). We posit that the rotation of the VSLD bundle can impact the conformation of the pore by exerting a pull on the TRP domain (Fig. 5f). It is also interesting to note that the rotation of the VSLD bundle widens the putative PIP_2_ binding pocket that is made up of the pre-S1, S1, S4, and the S4-S5 linker^16,18,19^ (Fig. 5f) While it is tempting to speculate that the conformational change in the VSLD may destabilize PIP_2_ binding and play a role in desensitization, we observe a density in the putative PIP_2_ site regardless of the conformation of the channel (Supplementary Data Fig. 13).

These conformational changes caused by full Ca^2+^ binding result in a significantly increased engagement between the cytoplasmic, transmembrane, and membrane-proximal domains, as well as tightening of cytoplasmic inter-protomer interfaces (Fig. 6 and Supplementary Data Fig. 14). Overall, the surface area between cytoplasmic domains from neighboring protomers increases from ∼ 4500 Å^2^ (in structures where the rib helix interface is formed, but either no Ca^2+^ or only cytoplasmic Ca^2+^ is bound, e.g. TRPM5_37-C0_ or TRPM5_18CA-C0_) to ∼ 6900 Å^2^ in TRPM5_37CA-C0_ (Supplementary Data Fig. 14). Two interfaces undergo notable tightening: the rib helix interface (Fig. 6a-b) and the interface between MHR4 and the pre-S1, coupling domain, TRP domain and the S4-S5 linker of the neighboring protomer (Fig. 6c-d). At the rib helix interface, the rotation extends the interface between the MHR1/2 and the rib helix as well as MHR4 (Fig. 6a-b). At the same time, the rotation changes the angle of MHR4, enabling it to engage with the transmembrane and membrane-proximal regions of the neighboring protomer and coupling the cytoplasmic domains to the membrane-bound regions (Fig. 6c-d). Overall, the conformational changes induced by the binding of Ca^2+^ to the VSLD site allow the rib helix interface to couple directly with the transmembrane domain at a critical nexus for channel gating that includes the TRP helix and S4-S5 linker. A comparison of TRPM5_37CA-C0_ with the zebrafish TRPM5 open state (PDB ID 93PN)^20^ shows that their cytoplasmic domains (and cytoplasmic inter-protomer interfaces) adopt a near identical conformation (Supplementary Data Fig. 15). We propose that this linkage is an essential component of the activation process of mammalian TRPM5.

**Fig. 6.**
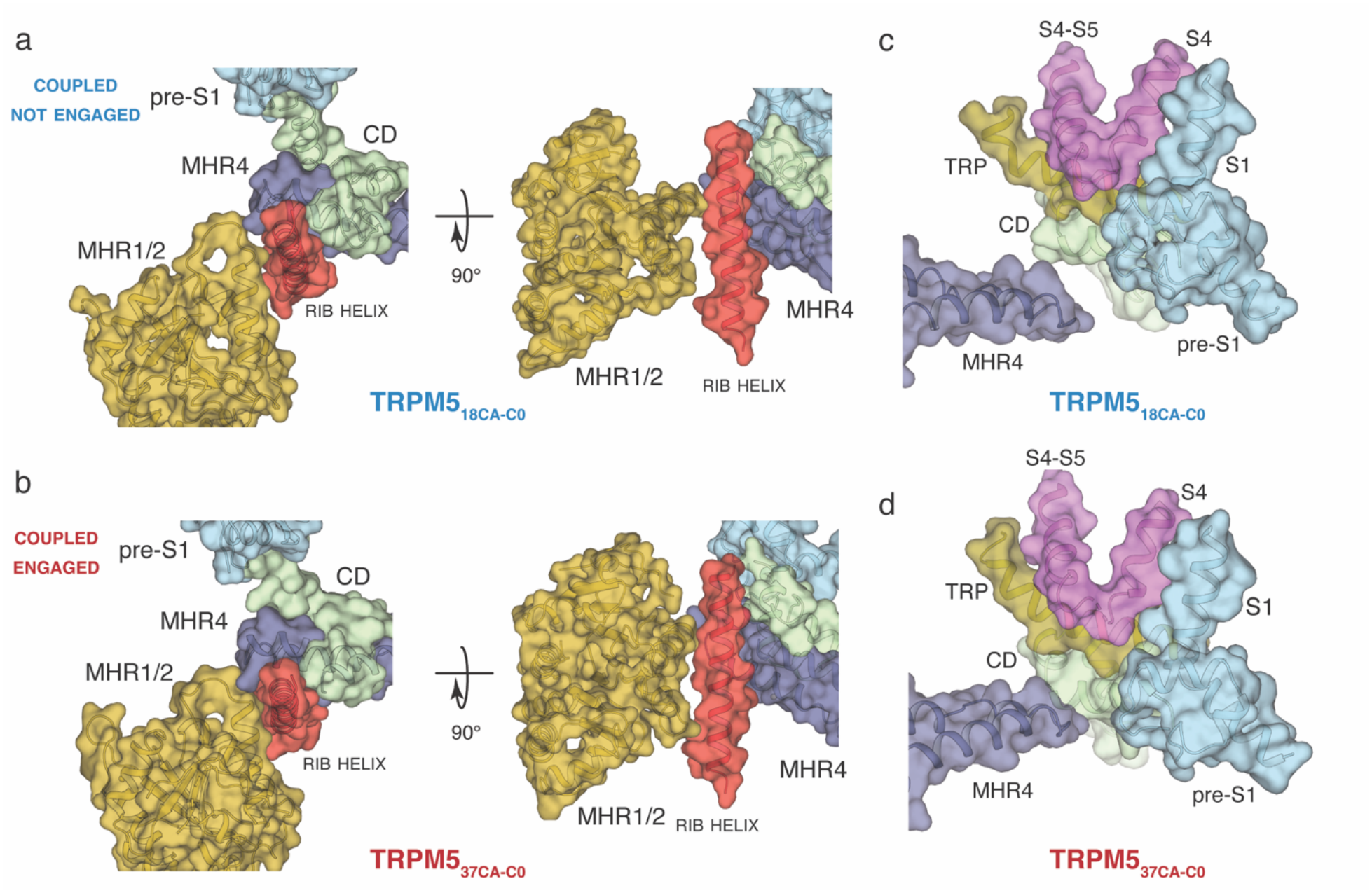
Increased coupling resulting from Ca^2+^ binding to both the cytoplasmic and transmembrane domain sites. **a** The rib helix interface of the TRPM5_18CA-C0_ viewed from the membrane plane. **b** The rib helix interface of the TRPM5_37CA-C0_ viewed from the membrane plane. In **a** and **b** MHR1/2 is colored in gold, rib helix colored in red, MHR4 colored in purple, coupling domain (CD) colored in mint green, pre-S1 colored in light blue. All elements are shown in cartoon and surface representation. **c** The interface between MHR4 and the membrane-bound and membrane-proximal regions of the neighboring protomer in TRPM5_18CA-C0._ **d** The interface between MHR4 and the membrane-bound and membrane-proximal regions of the neighboring protomer in TRPM5_37CA-C0._ In **c** and **d** MHR4 is colored in purple, pre-S1 and S1 are colored in light blue, CD is colored in mint green, the TRP domain is colored in olive green, and S4 and S4-S5 are colored in magenta.

## Discussion

Here we have shown that the cytoplasmic domains and interfaces play critical roles in the Ca^2+^-dependent gating and temperature modulation of a mammalian TRPM5 channel. Our data shows that, in the absence of Ca^2+^, the MHR1/2 of rat TRPM5 rotates around its central β sheet axis, resulting in variety of channel conformations where the cytoplasmic parts of the protomers do not interact with each other (uncoupled conformations). Importantly, the MHR1/2 rotation is not coupled to the transmembrane domains, which adopt the same conformation regardless of the MHR1/2 position. Warm temperatures and Ca^2+^ binding to the cytoplasmic Ca^2+^ site can drive MHR1/2 to rotate sufficiently to form interactions with the neighboring protomer and adopt a coupled conformation by establishing the rib helix interface. This primes the channel for opening (Fig. 7). Indeed, our experiments show that crosslinking the rib helix interface (MHR1/2 T128C to MHR4 S590C) results in channels that have increased activity and even open in the absence of Ca^2+^. Based on our data, we propose that both warm temperature and Ca^2+^ binding at the cytoplasmic site converge on a common mechanism: they favor the formation of the rib helix interface, shift the conformational equilibrium towards coupled states, and lower the energetic barrier to channel opening. It is also important to note that neither temperature nor Ca^2+^ binding at the cytoplasmic site act as a binary conformational switch. Instead, these stimuli alter the conformational equilibrium so that as we observe both coupled and uncoupled conformations at 37 °C and when the cytoplasmic Ca^2+^ site is occupied.

**Fig. 7.**
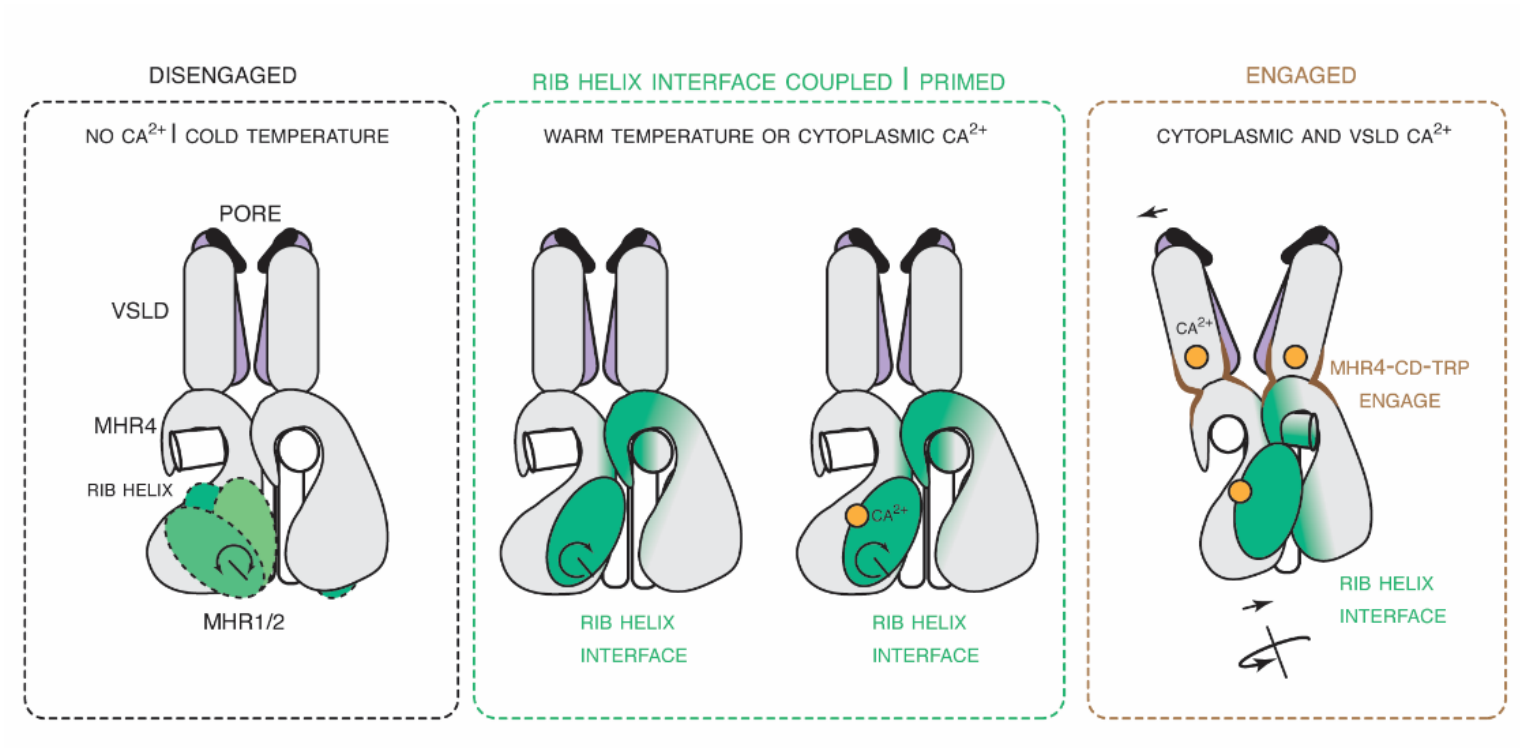
The proposed roles of the individual Ca^2+^ sites and temperature in TPRM5 channel gating. In the absence of Ca^2+^ and at cool temperatures, the MHR1/2 rotates around its internal beta sheet axis. Once the cytoplasmic Ca^2+^ site is occupied, or at warm temperatures, the TRPM5 samples conformations where MHR1/2 is rotated enough to engage with the rib helix and MHR4 of the neighboring protomer and form the rib helix interface. Formation of this interface is critical for channel opening. Upon Ca^2+^ binding at the VSLD site, the protomers rotate counterclockwise (when viewed from the extracellular space). This rotation leads to engagement of the TM and cytoplasmic domains and further tightens the rib helix interface, leading to conformational changes in the TM.

Because heating or Ca^2+^ binding at the cytoplasmic site alone are not sufficient to activate TRPM5 channels (Fig. 1a-b)^16,17^, we would not expect to capture an open conformation under these conditions. Indeed, the pore domains captured in these conditions all adopt similar non-conducting conformations (∼12-14 Å measured between Cα of opposing pore-facing I974 residues, Supplementary Figs. 5 and 10). Interestingly, at warm temperatures we observe a π-helix in the S6 which is not evident at cooler temperatures. Because we observe this both in the absence and presence of Ca^2+^, we hypothesize that the π-helix structure might be favored at warmer temperatures.

Our data indicates that channel opening can only happen if the VSLD site is occupied. Ca^2+^ binding to the VSLD induces conformational changes that provide the critical coupling between the cytoplasmic and membrane domains. This is in agreement with numerous reports on the role of the VSLD site in TRPM channel gating^17–19,21–26^. This site has also been studied in zebrafish TRPM5, where a recent study found that pharmacological modulation of the VSLD site by 5-chloro-N-((5-chlorothiazol -2-yl)methyl)benzo[d]isothiazol-6-amine (CBTA) can, in the absence of Ca^2+^, prompt channel opening^20^. Indeed, a comparison with the open conformation of the zebrafish TRPM5 in complex with CBTA^20^ (PDB ID 93PN) shows that the cytoplasmic domains of the fully Ca^2+^ bound TRPM5_37CA-C0_ adopt a near identical conformation and that the same inter-protomer interfaces are present in both structures (Supplementary Data Fig. 15). However, the transmembrane domains adopt slightly different conformations that result in differently positioned pore helices and a slightly narrower gate opening in TRPM5_37CA-C0_. We have previously shown that zebrafish TRPM5 has minimal desensitization compared with the human and rat channels^16^, which is likely why it was possible to capture zebrafish TRPM5 in an open conformation. We posit that the pore of the TRPM5_37CA-C0,_ along with the pores of the entire TRPM5_37CA_ ensemble, represent desensitized states. We base this on the fact that the channels are fully bound to Ca^2+^, and that we do not observe significantly larger pore gate openings (measured as Cα-Cα distances between opposing I974 residues) in this ensemble compared to our Ca^2+^ free ensembles. In this regard, we also note that both coupled and uncoupled channels can enter desensitized states. Namely, our crosslinking experiments show that engagement at the rib helix interface does not prevent channels from desensitizing, which proceeds with kinetics that are similar to those observed in the WT channel. We therefore posit that desensitization must require conformational changes within the transmembrane domain and pore. However, it seems likely that desensitization also weakens the coupling between the transmembrane and cytoplasmic domains as well as at the rib helix interface, which would explain why we still observe uncoupled conformations even when both Ca^2+^ sites are occupied instead of observing only coupled states.

Our data brings about a few interesting insights into temperature-dependent modulation of mammalian TRPM5. We show that warm temperature has a mild positive effect on TRPM5 channel Ca^2+^-dependent activation and our structural data indicate that warm temperatures have a positive influence on the Ca^2+^ affinity of both the cytoplasmic and VSLD sites in TRPM5. The mutually sensitizing relation between these two endogenous stimuli is consistent with our conclusion that heat and Ca^2+^ binding to the cytosolic domain induce similar conformational changes. Interestingly, our functional experiments show that warm temperature also significantly accelerates Ca^2+^-dependent desensitization. Here we found that the onset of channel desensitization at 37 °C is relatively independent of the concentration of intracellular Ca^2+^ so that channels become desensitized at conditions where they do not reach full activation. Physiologically, this would leave a relatively narrow range of conditions in which the channel could function before becoming desensitized. We speculate that additional factors might be present in cells where TRPM5 is natively expressed that can delay the onset of desensitization. While PIP_2_ might be one such factor, we have previously shown that TRPM5 Ca^2+^-dependent desensitization can only partially be rescued by addition of high concentrations of a water-soluble PIP_2_ analogue^16^. While this may be related to differences between short-chain and natural PIP_2_ species, our current data offers an alternative explanation for this: if Ca^2+^ binding in the VSLD structurally alters the PIP_2_ site, PIP_2_ would not be able to engage the site effectively and rescue the channel from desensitization. However, this hypothesis requires more investigation as the putative PIP_2_ site in our maps is occupied to some extent regardless of the conformation of the channel.

Finally, we note that the cytoplasmic domains and formation and dissolution of their interfaces have been shown to play a role in the gating of other TRPM channels that are regulated by very different means (e.g, Ca^2+^, ADP-Ribose, Gβγ subunits)^23,26–28^. This suggests the existence of a shared gating mechanism that can be adapted to the particular requirements of the protein and highlights the cytoplasmic assembly as a key regulatory structure in TRPM channels.

## Methods

### Protein expression and purification

Expression and purification of rat TRPM5 was performed as previously outlined^16^. In brief, rat TRPM5 was cloned into a pEG BacMam vector in frame with an N-terminal FLAG tag, and expressed HEK293 GnTI^-^ cells grown in Freestyle 293 Media supplemented with 2% (v/v) FBS and 1% (v/v) penicillin-streptomycin. Cultures were grown at 37⁰ C, 120 rpm, and 8% CO_2_ for ∼18 hours after which 10 mM sodium butyrate was added, and the temperature was lowered to 30⁰ C. After an additional ∼48 hours, cells were pelleted and resuspended in a buffer A (150 mM NaCl, 50 mM Tris pH 8.0, 2 mM DTT) supplemented with a protease inhibitor cocktail (1 μg μL^-1^ leupeptin, 1.5 μg μL^-1^ Pepstatin, 0.84 μg μL^-1^ aprotinin, 0.3 mM PMSF), 14.3 mM beta-mercaptoethanol, and DNAse I. For the EGTA conditions, 3 mM EGTA was added to buffer A. For the Ca conditions, 2 mM CaCl_2_ was added to buffer A.

Cells were solubilized for 1 hour at 4 °C in 1% (w/v) digitonin (Sigma Aldrich). Insoluble material was removed by centrifugation at 35,260 xg for 30 minutes at 4 °C. The supernatant was then incubated with anti-FLAG M2 resin (Millipore-Sigma) for one hour at 4 °C and eluted in Buffer C (150 mM NaCl, 50 mM Tris pH 8.0, 2 mM DTT, 0.1 mM LMNG, 0.01mM CHS, 0.1 mg mL^-1^ FLAG peptide). For the EGTA conditions, 3 mM EGTA was added to buffer C. For the Ca conditions, 2 mM CaCl_2_ was added to buffer C.

The eluate was run on a Superose 6 column (Cytiva) equilibrated with Buffer B (150 mM NaCl, 50 mM Tris pH 8.0, 2 mM DTT, 0.1 mM LMNG, 0.01mM CHS). For the EGTA conditions, 3 mM EGTA was added to buffer B. For the Ca conditions, 2 mM CaCl_2_ was added to buffer B. Peak fractions were concentrated to ∼3 mg mL^-1^ before cryo-EM sample preparation.

### Cryo-EM sample preparation

For the TRPM5_18_ and TRPM5_18CA_ conditions, the Vitrobot Mark IV chamber was set to 18 °C and 100% humidity. 3µL of protein was deposited onto freshly glow discharged UltraAuFoil 1.2/1.3 300 mesh grids. After a wait time of 10s for TRPM5_18_ or 5s for TRPM5_18CA_ the grid was blotted for 1.5s on both sides with Ø55/20mm, Grade 595 filter paper (Ted Pella) and a blot force of 3, upon which it was immediately plunged into liquid ethane. The humidifier was off during this process. The same procedure was followed for the TRPM5_37_ and TRPM5_37CA_ conditions, except that the Vitrobot Mark IV chamber was set to 37 °C and 100% humidity, the forceps were equilibrated to a temperature of 37 °C prior to grid handling, and the grid was allowed to equilibrate to temperature prior to sample deposition

### Cryo-EM grid screening, data collection, and processing

All grids were screened in house, using Glacios Cryo-Electron Microscope equipped with Falcon 4i Direct Electron Detector and Selectris energy filter. Grids of suitable quality were sent to PNCC for data collection. All data were collected using the 300 keV Titan Krios with a Gatan K3 Direct Electron Detector in conjunction with a Gatan BioContinuum HD Imaging Filter operating at 20 eV.

### TRPM5_18_

For the TRPM5_18_ sample we collected 4,436 movies (40 frames/ movie) with a total exposure of 55 e/Å^2^ and a defocus range of -1.0 to -2.3 μm. Nominal magnifications used for the acquisition was 81,000 x corresponding to a physical pixel size of 1.0655 Å/pixel.

The data was processed in CryoSPARC^29^. Patch motion correction^30^ was used on 4,436 dose-weighted movies. The motion corrected micrographs were subject to patch CTF estimation^29^ and curation. This yielded a stack of 3,649 movies which were subjected to both blob (1.8 M particles) and template (2.6 M particles) pickers (3.9 M unique particles total). Following particle curation, both sets were extracted binned at 4×4 (4.262 Å/pixel, 94 pixel box size), and each set of particles was then subjected to 2D classification (200 classes, 40 online-em iterations, 1000 batch size). The best classes were selected from each 2D classification job, merged, and the duplicate particles removed. This yielded 2.5 M particles which were extracted binned at 2×2 (2.13 Å/pixel, 188 pixel box size) and subjected to 4 rounds of 2D classification (140 classes, 40 online-em iterations, 1000 batch size). The best classes were selected, yielding 616k particles. These were then used in an Ab initio 3D reconstruction (3 classes, initial resolution 25, max resolution 10, symmetry C4, class similarity 0). The best class (288 k particles) was subjected to a further round of Ab initio reconstruction (2 classes, initial resolution 25, max resolution 10, symmetry C4, class similarity 0). Particles corresponding to the best class (192 k) were extracted binned at 1×1 (1.0655 Å/pixel, 376 pixel box size) and subjected to Non-Uniform Refinement with C4 symmetry, resulting in a map of 4 Å overall resolution. A 3D classification with focus on the cytoplasmic domains yielded 5 distinct classes (Class 0: 38.2 k particles, 4.5 Å; Class 1: 37.8 k particles, 4.7 Å; Class 2: 36.6 k particles, 6.1 Å; Class 3: 36.3 k particles, 4.7 Å; Class 4: 43.8 k particles, 6.5 Å). Each of these was subjected to symmetry expansion and local refinement, yielding the improved final maps at: Class 0: 4.2 Å; Class 1: 4.5 Å; Class 2: 4.5 Å; Class 3: 4.3 Å; Class 4: 4.8 Å.

### TRPM5_18CA_

For the TRPM5_18CA_ sample we collected 5,066 movies (40 frames/ movie) with a total exposure of 55 e/Å^2^ and a defocus range of -1.0 to -2.3 μm. Nominal magnifications used for the acquisition was 81,000 x corresponding to a physical pixel size of 1.0655 Å/pixel.

The data was processed in CryoSPARC^29^. Patch motion correction^30^ was used on 5,066 dose-weighted movies. The motion corrected micrographs were subject to patch CTF estimation^29^ and curation. This yielded a stack of 4,211 movies which were subjected to both blob (2.2 M particles) and template (3.1 M particles) pickers (4.7 M unique particles total). Following particle curation, both of these sets were extracted binned at 4×4 (4.262 Å/pixel, 94 pixel box size), and each set of particles was then subjected to 2D classification (200 classes, 40 online-em iterations, 1000 batch size). The best classes were selected from each 2D classification job, merged, and the duplicate particles removed. This yielded 880k particles which were extracted binned at 2×2 (2.13 Å/pixel, 188 pixel box size) and subjected to 2D classification (140 classes, 40 online-em iterations, 1000 batch size). The best classes were selected, yielding 590k particles. These were then used in an Ab initio 3D reconstruction (4 classes, initial resolution 25, max resolution 10, symmetry C4, class similarity 0). The best class (326 k particles) was subjected to a further round of Ab initio reconstruction (4 classes, initial resolution 25, max resolution 10, symmetry C4, class similarity 0). Particles corresponding to the best class (261 k) extracted binned at 1×1 (1.0655 Å/pixel, 376 pixel box size) and subjected to Heterogeneous Refinement (4 classes, 3 decoy maps). The clean 215k particle set was subjected to Non-Uniform Refinement with C4 symmetry, resulting in a map of 3.5 Å overall resolution. A 3D classification with focus on the cytoplasmic domains yielded 5 distinct classes (Class 0: 43.2 k particles, 3.7 Å; Class 1: 43.5 k particles, 4.1 Å; Class 2: 49.3 k particles, 4.1 Å; Class 3: 43 k particles, 3.9 Å; Class 4: 36.7 k particles, 4.1 Å). Each of these was subjected to symmetry expansion and local refinement, yielding the improved final maps at: Class 0: 3.4 Å; Class 1: 3.7 Å; Class 2: 3.6 Å; Class 3: 3.5 Å; Class 4: 3.7 Å.

### TRPM5_37_

For the TRPM5_37_ sample we collected 9,502 movies (40 frames/ movie) with a total exposure of 55 e/Å^2^ and a defocus range of -1.0 to -2.3 μm. Nominal magnifications used for the acquisition was 81,000 x corresponding to a physical pixel size of 1.0655 Å/pixel.

The data was processed in CryoSPARC^29^. Patch motion correction^30^ was used on 9,502 dose-weighted movies. The motion corrected micrographs were subject to patch CTF estimation^29^ and curation. This yielded a stack of 6,347 movies which were subjected to both blob (3.2 M particles) and template (4.6 M particles) pickers (7M unique particles total). Following particle curation, both of these sets were extracted binned at 4×4 (4.262 Å/pixel, 94 pixel box size), and each set of particles was then subjected to 2D classification (200 classes, 40 online-em iterations, 1000 batch size). The best classes were selected from each 2D classification job, merged, and the duplicate particles removed. This yielded 1.3M particles which were extracted binned at 2×2 (2.13 Å/pixel, 188 pixel box size) and subjected to 2D classification (140 classes, 40 online-em iterations, 1000 batch size). The best classes were selected, yielding 690k particles. The particle set was additionally cleaned up by two further rounds of 2D classification (100 classes, 40 online-em iteration, 1000 batch size), yielding 356k particles. These were then used in an Ab initio 3D reconstruction (4 classes, initial resolution 25, max resolution 10, symmetry C4, class similarity 0). The best class (326 k particles) was subjected to a further round of Ab initio reconstruction (2 classes, initial resolution 35, max resolution 10, symmetry C4, class similarity 0). Particles corresponding to the best class (251 k) extracted binned at 1×1 (1.0655 Å/pixel, 376 pixel box size) and subjected to Non-Uniform Refinement with C4 symmetry, resulting in a map of 3.9 Å overall resolution. This map was used to generate a new template for particle picking. The new template was used to pick a new set of particles (5.3M), which were extracted binned at 4×4 (4.262 Å/pixel, 94 pixel box size), and subjected to 5 rounds of 2D classification (200 classes, 40 online-em iterations, 1000 batch size). The best classes were extracted binned at 2×2 (2.13 Å/pixel, 188 pixel box size), and cleaned up with another two rounds of 2D classification (100 classes, 40 online-em iterations, 1000 batch size). The best classes were extracted binned at 1×1 (1.0655 Å/pixel, 376 pixel box size) and subjected to Ab initio reconstruction (3 classes, initial resolution 35, max resolution 10, symmetry C4, class similarity 0), resulting in one good class (252k particles) that refined to an overall resolution of 3.9 Å in Non-Uniform Refinement. These particles (252k) were merged with the best particles used to generate the template (251k), and the duplicates were removed yielding a total dataset of 350k particles. These were subjected to Non-Uniform Refinement, yielding a map at 3.8 Å overall resolution.

A 3D classification with focus on the cytoplasmic domains yielded 5 distinct classes (Class 0: 77.3 k particles, 4.5 Å; Class 1: 53.5 k particles, 6.9 Å; Class 2: 69.8 k particles, 4.1 Å; Class 3: 76.7 k particles, 4.4 Å; Class 4: 68.6 k particles, 4.5 Å). Each of these was subjected to symmetry expansion and local refinement, yielding the improved final maps at: Class 0: 4.1 Å; Class 1: 4.7 Å; Class 2: 3.7 Å; Class 3: 4.1 Å; Class 4: 4.3 Å.

### TRPM5_37CA_

For the TRPM5_37CA_ sample we collected 4,687 movies (40 frames/ movie) with a total exposure of 55 e/Å^2^ and a defocus range of -1.0 to -2.3 μm. Nominal magnifications used for the acquisition was 81,000 x corresponding to a physical pixel size of 1.0655 Å/pixel.

The data was processed in CryoSPARC^29^. Patch motion correction^30^ was used on 4,687 dose-weighted movies. The motion corrected micrographs were subject to patch CTF estimation^29^ and curation. This yielded a stack of 3,903 movies which were subjected to both blob (2 M particles) and template (2.8 M particles) pickers (4.4M unique particles total). Following particle curation, both of these sets were extracted binned at 4×4 (4.262 Å/pixel, 94 pixel box size), and each set of particles was then subjected to 2D classification (200 classes, 40 online-em iterations, 1000 batch size). The best classes were selected from each 2D classification job, merged, and the duplicate particles removed. This yielded 1.9M particles which were subjected to two rounds of 2D classification (200 classes, 40 online-em iterations, 1000 batch size). The best classes were selected, yielding 159k particles which were extracted binned at 2×2 (2.13 Å/pixel, 188 pixel box size). These were then used in an Ab initio 3D reconstruction (2 classes, initial resolution 15, max resolution 10, symmetry C4, class similarity 0). The best class (127 k particles) was extracted binned at 1×1 (1.0655 Å/pixel, 376 pixel box size) and subjected to Non-Uniform Refinement with C4 symmetry, resulting in a map of 3.9 Å overall resolution. A 3D classification with focus on the cytoplasmic domains yielded 4 distinct classes (Class 0: 29.1k particles, 3.6 Å; Class 1: 34.2 k particles, 4.6 Å; Class 2: 31.5 k particles, 4.8 Å; Class 3: 31.9 k particles, 4.4 Å). Each of these was subjected to symmetry expansion and local refinement, yielding the improved final maps at: Class 0: 3.3 Å (whole protomer), 3.9 Å (TM only); Class 1: 4.1 Å; Class 2: 4.1 Å; Class 3: 3.9 Å.

### Model building

The TRPM5 models were built into their respective focused cryo-EM electron maps in Coot^31^, using the previously solved rat TRPM5 structure^16^ as a starting model. The structures were built and real-space refined in Coot, with ideal geometry constraints where appropriate. The models were iteratively refined using the Phenix Real Space Refine utility^32^ by global minimization and rigid body, while maintaining high weight on ideal geometry and secondary structure restraints. Molprobity^33^ (http://molprobity.biochem.duke.edu/) was used to identify problematic regions, which were subsequently rebuilt in Coot. The full maps were used to build the tetrameric structures.

### Cell culture for patch-clamp electrophysiology

HEK293 cells were kept at 37 °C with 5% CO_2_ and grown in Dulbecco’s modified Eagle’s medium (DMEM) with high glucose, pyruvate, L-glutamine, and phenol red, supplemented with 10% fetal bovine serum (vol/vol) and 10 mg mL^-1^ gentamicin. For transfection, cells were detached with trypsin, re-suspended in DMEM and seeded onto 3 mL dishes with No. 1 glass coverslips that were pre-treated for 30 minutes with Fibronectin (0.1 mg mL^-1^ in PBS, Millipore Sigma). Transfections were performed on the same day using FuGENE HD Transfection Reagent (Fugent LLC). Channel constructs were co-transfected with pGreen-Lantern (referred to as GFP in the text, Invitrogen) at a ratio of 1:2. Patch-clamp recordings were done 18-36 h after transfection.

### Patch-clamp electrophysiology

Patch clamp recordings were performed on transiently transfected HEK293 cells using the inside-out configuration. Data were acquired and digitized with a dPatch amplifier system and SutterPatch software (Sutter Instrument, Novato CA), and analyzed using Igor Pro 8.04 (Wavemetrics, Portland, OR). Pipettes were pulled from borosilicate glass (1.5 mm O.D. x 0.86 mm I.D. x 10 mm L; Harvard Apparatus) using a Sutter P-97 puller and heat-polished to final resistances between 1 and 5 MΩ using a MF-200 microforge (World Precision Instruments). An agar bridge (1M KCl; 4% weight/vol agar; teflon tubing) was used to connect the ground electrode chamber and the main recording chamber. The intracellular and pipette solution consisted of (mM): 150 NaCl, 10 HEPES, 5 EGTA, pH 7.4 (NaOH). A stock of 2.4 M CaCl_2_ was used to prepare Ca^2+^-containing recording solutions, as previously described^16^. Specifically, the following stock solution volumes were used to make the test solutions at each of the following free Ca^2+^ concentrations (20 mL volume): 0.6 μM Ca^2+^, 32.6 μL; 1.5 μM Ca^2+^, 36.2 μL; 5 μM Ca^2+^, 40.8 μL; 25 μM Ca^2+^, 44.6 μL; 61 μM Ca^2+^, 47 μL. DTT-containing solutions were prepared from a fresh 1 M stock in water. Solutions containing H_2_O_2_ were prepared from a 30% (w/w) (9.8 M) stock with stabilizer.

A gravity-fed motorized perfusion system (RSC-200, BioLogic, France) was used to switch between recording solutions. We performed all recordings using a temperature-controlled Delta T imaging chamber (Bioptechs). The Delta T chamber enables uniform and rapid temperature changes by delivering heat directly from the cover glass, which has an electrically conductive coating on the underside opposite to where cells sit. We recorded temperature in all experiments using a small thermistor probe placed a few millimeters away from the patch pipette tip. Temperature was rapidly increased during recordings using the heat shock mode of the delta T system. Voltage- and temperature-current relations were obtained using a train of voltage ramps from -140 to +200 mV with a duration of 1 s, an inter-ramp interval of 0.6 s, and a holding potential of 0 mV. For the time courses of desensitization and the cysteine crosslinking experiments, currents were elicited using trains of ±140 mV pulses of 200 ms duration applied every 200 ms from a holding potential of 0 mV. Time courses were obtained by plotting the mean steady-state current at the end of each pulse as a function of time. For the desensitization experiments, currents were normalized by the current amplitude at +140 mV at the time of patch excision at t = 0 s. In these experiments we defined t_0.5_ as the time interval over which the current amplitude had decayed by 50% from its initial value at t = 0. In the cysteine crosslinking experiments, quantitative comparison between the different experimental conditions was done using the mean steady state current values at each experimental condition. Statistical significance was evaluated using two-tailed, paired t-tests. Data was acquired at 5 kHz and low-pass filtered at 1 kHz.

### Cell lines

HEK293GnTI^-^ cells were purchased from ATCC with authentication records. The cells were not additionally authenticated nor tested for mycoplasma contamination prior to this study. HEK293 cells from ATCC (CRL-1573) used for electrophysiology tested negative for mycoplasma.

## Data and materials availability

The cryo-EM maps have been deposited in the Electron Microscopy Data Bank (EMDB) under accession codes EMD-79721 (TRPM5_18-U0_/TRPM5_18C-EGTA, Class 0_), EMD-79723 (TRPM5_18-U0_/TRPM5 _18C-EGTA, Class 0, Focus Map_), EMD-79775 (TRPM5_18-U1_/TRPM5_18C-EGTA, Class 2_), EMD-79776 (TRPM5_18-U1_/TRPM5_18C-EGTA, Class 2, Focus Map_), EMD-79804 (TRPM5_18-U2_/TRPM5_18C-EGTA, Class 3_), EMD-79808 (TRPM5_18-U2_/TRPM5_18C-EGTA, Class 3, Focus Map_), EMD-79843 (TRPM5_37-C0_/TRPM5_37C-EGTA, Class 2_), EMD-79846 (TRPM5_37-C0_/TRPM5_37C-EGTA, Class 2, Focus Map_), EMD-79896 (TRPM5_37-U0_/TRPM5_37C-EGTA, Class 3_), EMD-79898 (TRPM5_37-U0_/TRPM5_37C-EGTA, Class 3, Focus Map_), EMD-79925 (TRPM5_37-U1_/TRPM5_37C-EGTA, Class 4_), EMD-79927 (TRPM5_37-U1_/TRPM5_37C-EGTA, Class 4, Focus Map_), EMD-79980 (TRPM5_18CA-C0_/TRPM5_18C-Ca, Class 0_), EMD-79992 (TRPM5_18CA-C0_/TRPM5_18C-Ca, Class 0, Focus Map_), EMD-90044 (TRPM5_18CA-U0_/TRPM5_18C-Ca, Class 1_), EMD-90045 (TRPM5_18CA-U0_/TRPM5_18C-Ca, Class 1, Focus Map_), EMD-90044 (TRPM5_18CA-U1_/TRPM5_18C-Ca, Class 2_), EMD-90045 (TRPM5_18CA-U1_/TRPM5_18C-Ca, Class 2, Focus Map_), EMD-90064 (TRPM5_18CA-U2_/TRPM5_18C-Ca, Class 3_), EMD-90065 (TRPM5_18CA-U2_/TRPM5_18C-Ca, Class 3, Focus Map_), EMD-90010 (TRPM5_18CA-U3_/TRPM5_18C-Ca, Class 4_), EMD-90011 (TRPM5_18CA-U3_/TRPM5_18C-Ca, Class 4, Focus Map_), EMD-90100 (TRPM5_37CA-C0_/TRPM5_37C-Ca, Class 0_), EMD-90107 (TRPM5_37CA-C0_/TRPM5_37C-Ca, Class 0, Focus Map_), EMD-90148 (TRPM5_37CA-C1_/TRPM5_37C-Ca, Class 1_) EMD-90149 (TRPM5_37CA-C1_/TRPM5_37C-Ca, Class 1, Focus Map_), EMD-90155 (TRPM5_37CA-U0_/TRPM5_37C-Ca, Class 2_), EMD-90156 (TRPM5_37CA-U0_/TRPM5_37C-Ca, Class 2, Focus Map_), EMD-90166 (TRPM5_37CA-U1_/TRPM5_37C-Ca, Class 3_), and EMD-90167 (TRPM5_37CA-U1_/TRPM5_37C-Ca, Class 3, Focus Map_).

The PDB entries have been deposited in the Protein Data Bank (PDB) as 39RM (TRPM5_18-U0_/TRPM5_18C-EGTA, Class 0_), 39TD (TRPM5_18-U1_/TRPM5_18C-EGTA, Class 2_), 39UL (TRPM5_18-U2_/TRPM5_18C-EGTA, Class 3_), 39WC (TRPM5_37-C0_/TRPM5_37C-EGTA, Class 2_), 39YO (TRPM5_37-U0_/TRPM5_37C-EGTA, Class 3_), 40AB (TRPM5_37-U1_/TRPM5_37C-EGTA, Class 4_), 40CP (TRPM5_18CA-C0_/TRPM5_18C-Ca, Class 0_), 40ES (TRPM5_18CA-U0_/TRPM5_18C-Ca, Class 1_), 40EW (TRPM5_18CA-U1_/TRPM5_18C-Ca, Class 2_), 40FR (TRPM5_18CA-U2_/TRPM5_18C-Ca, Class 3_), 40DJ (TRPM5_18CA-U3_/TRPM5_18C-Ca, Class 4_), 40HF (TRPM5_37CA-C0_/TRPM5_37C-Ca, Class 0_), 40IM (TRPM5_37CA-C1_/TRPM5_37C-Ca, Class 1_), 40IY (TRPM5_37CA-U0_/TRPM5_37C-Ca, Class 2_), 40JQ (TRPM5_37CA-U1_/TRPM5_37C-Ca, Class 3_).

## Author contributions

S.J.K. purified the protein, prepared cryo-EM grids, and processed cryo-EM data. S.J.K. and L.Z. built and analyzed the atomic models. A.J.O. performed all electrophysiological experiments and analysis. All authors analyzed the data and wrote the paper.

## Competing Interests

The authors declare no competing interests.

## Ethics Declaration

Not applicable.

## Acknowledgments

Initial grid screening and sample optimization were performed at the University of Kansas Medical Center Cryo-EM facility. The TFS Glacios Cryogenic Electron Microscope with Selectris and Falcon 4i was funded by an NIH S10 High End Instrumentation Grant (1S10OD036339-01). Data were collected at the Pacific Northwest Cryo-EM Center (PNCC). A portion of this research was supported by NIH grant U24GM129547 and performed at the PNCC at OHSU and accessed through EMSL (grid.436923.9), a DOE Office of Science User Facility sponsored by the Office of Biological and Environmental Research (PNCC). We thank Omar Davulcu (PNCC) for assistance with cryo-EM data collection. This study was supported by start-up funds from The University of Kansas Medical Center and the Klingenstein Neuroscience Fellowship (L.Z), and start-up funds from the University of Texas at Austin (A. J.-O.).

## Notes

### Competing Interest Statement

The authors have declared no competing interest.

