## Supplementary Data for "Dissecting the effects of calcium and temperature on the structural gating transitions of a mammalian TRPM5 channel"

### Supplementary Data Figures

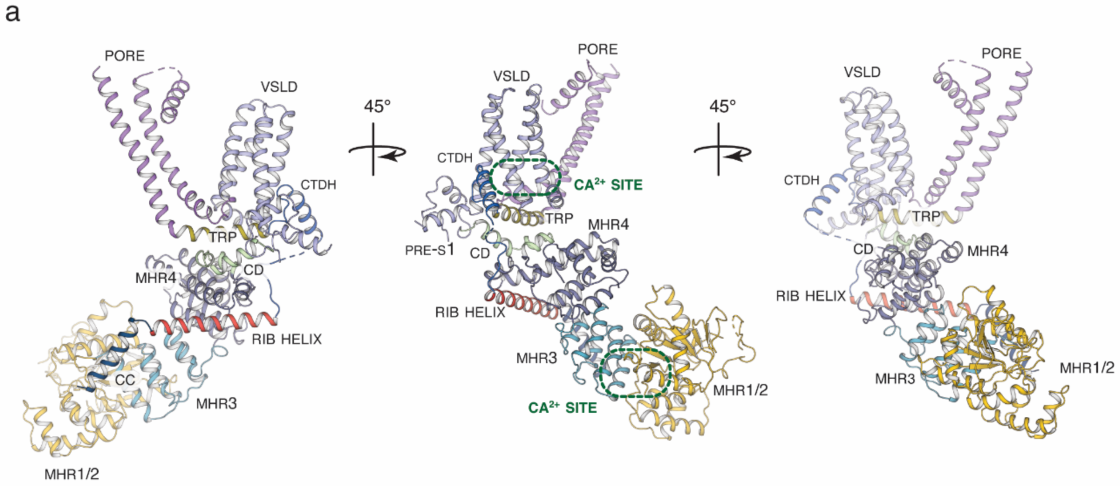


**Supplementary Data Fig. 1 Overview of TRPM5 structure a** The $Ca^{2+}$ binding sites are indicated with a box in the middle panel. CD-coupling domain; CC- coiled coil; CTDH- C-terminal helix. Structure used in the illustration is rat TRPM5 PDB ID 40CP.

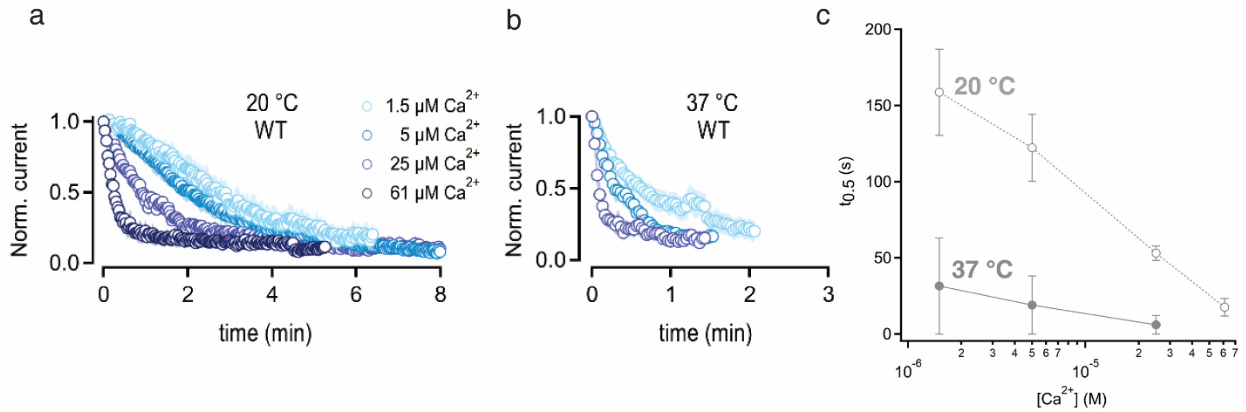



**Supplementary Data Fig. 2 Temperature accelerates $Ca^{2+}$-dependent desensitization** **a** Normalized current time courses of WT rTRPM5 channel desensitization recorded from inside-out patches in the presence of distinct intracellular $Ca^{2+}$ concentrations at 20 °C. Currents were elicited by trains of voltage steps to ± 140 mV and normalized to the peak current magnitude at t = 0. Data at +140 mV are shown as mean ± SEM (WT – 1.5 μM $Ca^{2+}$, n = 5; 5 μM $Ca^{2+}$, n = 5; 25 μM $Ca^{2+}$, n = 5; 61 μM $Ca^{2+}$, n = 5. **b** Normalized current time courses of WT rTRPM5 channel desensitization recorded from inside-out patches in the presence of distinct intracellular $Ca^{2+}$ at 37 °C. Currents were elicited by trains of voltage steps to ± 140 mV and normalized to the peak current magnitude at t = 0. Data at +140 mV are shown as mean ± SEM (WT – 1.5 μM $Ca^{2+}$, n = 7; 5 μM $Ca^{2+}$, n = 4; 25 μM $Ca^{2+}$, n = 7). **c** Summary plot describing the kinetics of desensitization for WT rTRPM5 as a function of intracellular $Ca^{2+}$ measured at either 20 or 37 °C. The time required for currents to decrease by 50% of their initial value ($t_{0.5}$) was quantified from experiments as in **a** and **b**, and shown for each experimental condition as the mean ± SEM.

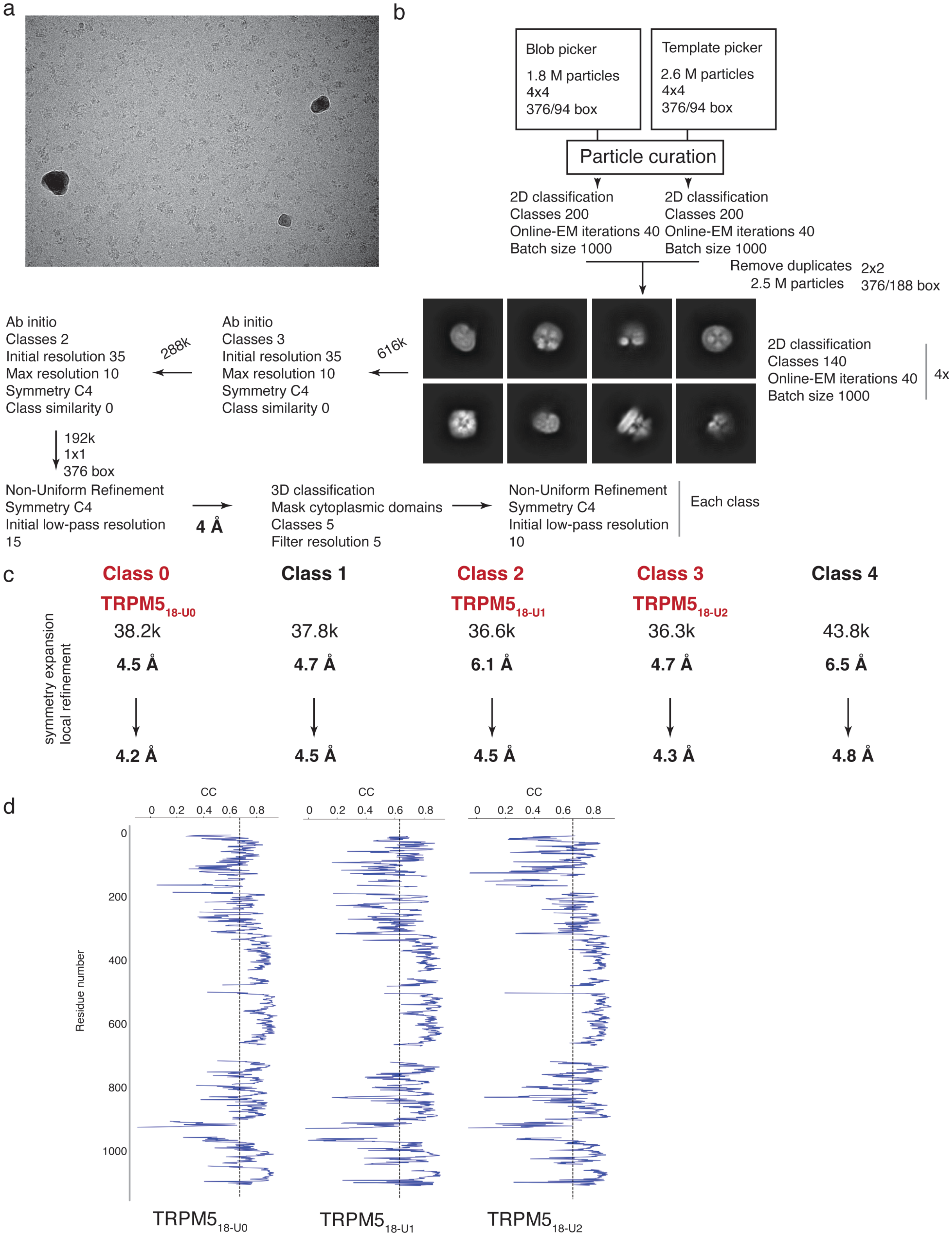



**Supplementary Data Fig. 3 Cryo-EM processing workflow for 18 °C EGTA a** Representative micrograph. **b** Processing workflow. **c** The populations identified at 18 °C in the absence of $Ca^{2+}$.

For each, the number of particles, and resolutions of the full and focused maps, are listed. Only the models for CLS0, CLS2, and CLS3 (corresponding to $TRPM5_{18\text{-}U0}$, $TRPM5_{18\text{-}U1,}$ and $TRPM5_{18\text{-}U2,}$ indicated in red) were built. **d** Per residue correlation coefficient (CC) plots for each built model calculated based on the focused map.

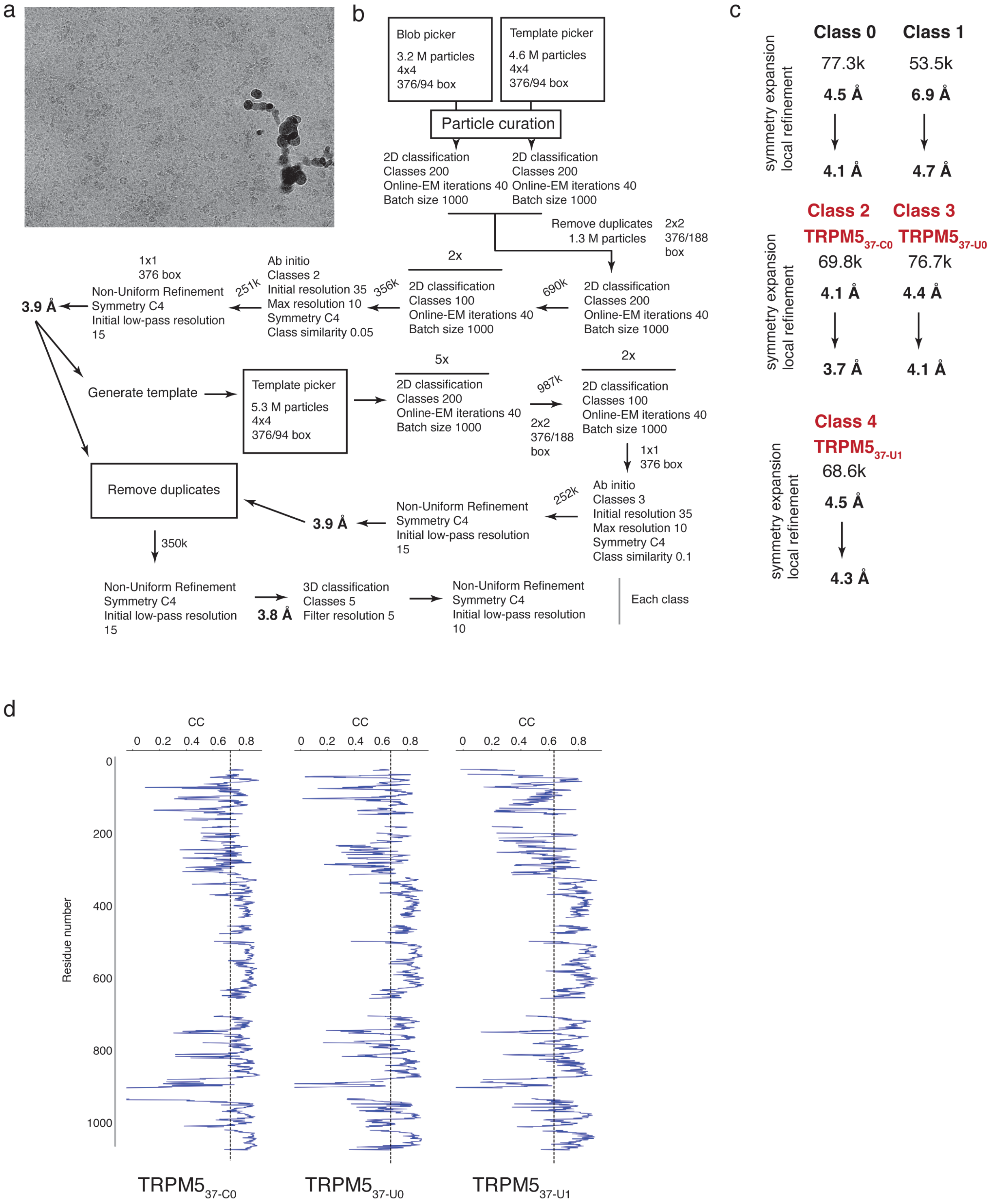



**Supplementary Data Fig. 4 Cryo-EM processing workflow for 37 °C EGTA a** Representative micrograph. **b** Processing workflow. **c** The populations identified at 37 °C in the absence of $Ca^{2+}$. For each, the number of particles, and resolutions of the full and focused maps, are listed. Only the models for CLS2, CLS3, and CLS4 ($TRPM5_{37-C0}$, $TRPM5_{37-U0}$, and $TRPM5_{37-U1}$, indicated in red) were built. **d** Per residue correlation coefficient (CC) plots for each built model calculated based on the focused map.

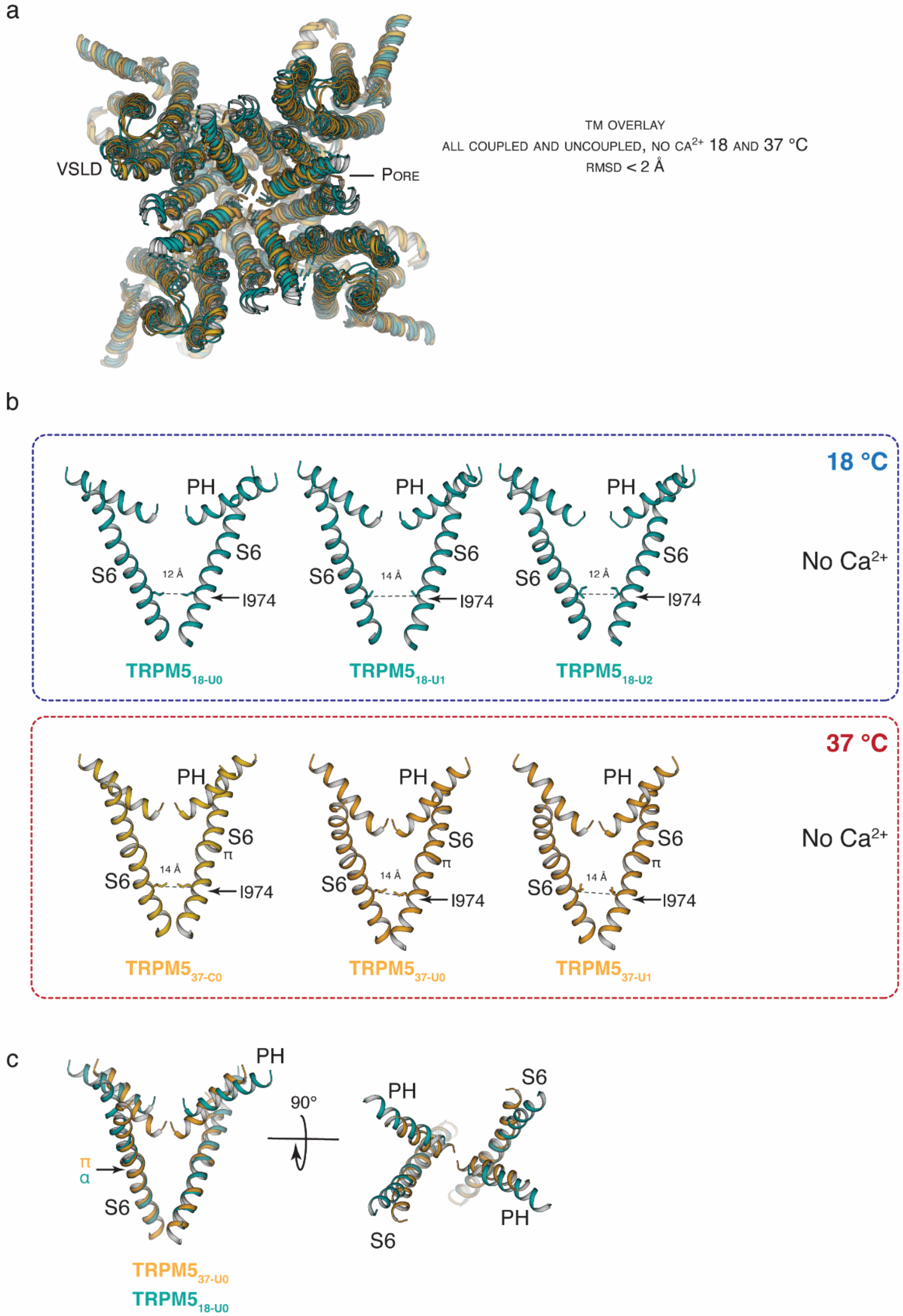


**Supplementary Data Fig. 5 The TM and pore conformations captured at 18 °C and 37 °C in the absence of $Ca^{2+}$ a** Overlay of all structures captured at 18 °C ($TRPM5_{18-U0-2}$, teal) and 37 °C ($TRPM5_{37-C0}$ and $TRPM5_{37-U0-1)}$, gold). View from the extracellular space. All structures adopt similar TM conformations. **b** Comparison of the pore-lining structures, S6 and the pore helix (PH) in the absence of $Ca^{2+}$ captured at 18 °C and 37 °C. The dashed lines indicate the distance between the $C\alpha$ of I974 of opposing protomers. **c** Overlay of the S6 and pore helices of $TRPM5_{18-U0}$ (teal) and $TRPM5_{37-C0}$ (gold) shown from the membrane plane and the extracellular space. The gate residue, I974 is indicated along with the position of the $\pi$-helix.

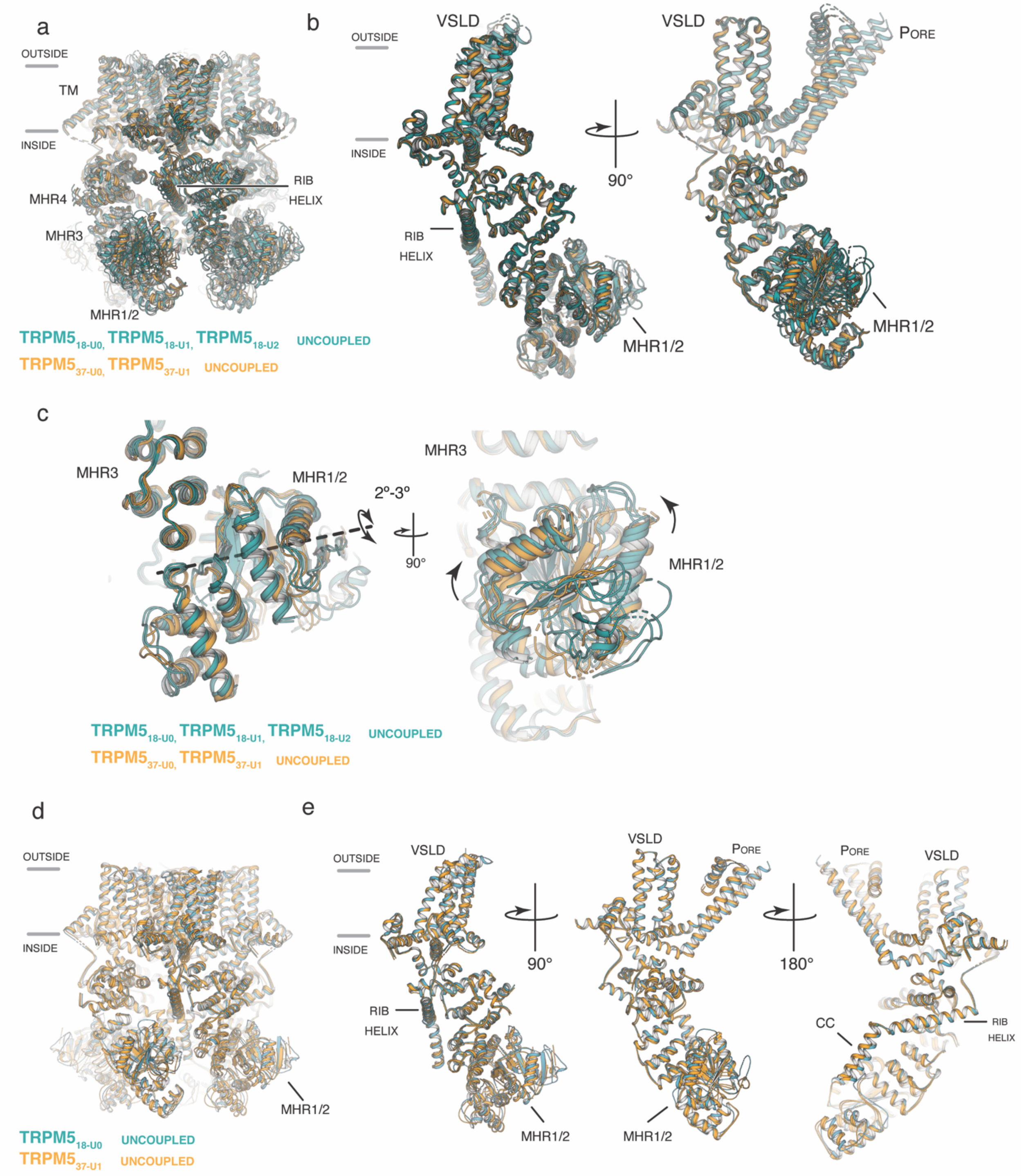



**Supplementary Data Fig. 6 Conformations captured at 18 °C and 37 °C in the absence of $Ca^{2+}$ sample the same conformational space a** Overlay of uncoupled structures captured at 18 °C ($TRPM5_{18-U0-2}$, teal) and structures captured at 37 °C ($TRPM5_{37-U0-1}$, gold). View from the membrane plane. **b** Overlay of single protomers of $TRPM5_{18-U0-2}$ (teal) and $TRPM5_{37-U0-1}$ (gold).

The greatest divergence is in the MHR1/2 region. **c** close-up of the alignment at the MHR1/2 region suggests rotation of the MHR1/2 domain around its central β-sheet axis results in the different conformations observed. **d-e** Overlay of the $TRPM5_{18\text{-}U0}$ (teal) and $TRPM5_{37\text{-}U1}$ (gold) shows that they adopt a near-identical conformation. **d** Alignment of the tetrameric channels viewed from the membrane plane. **e** Alignment of single protomers.

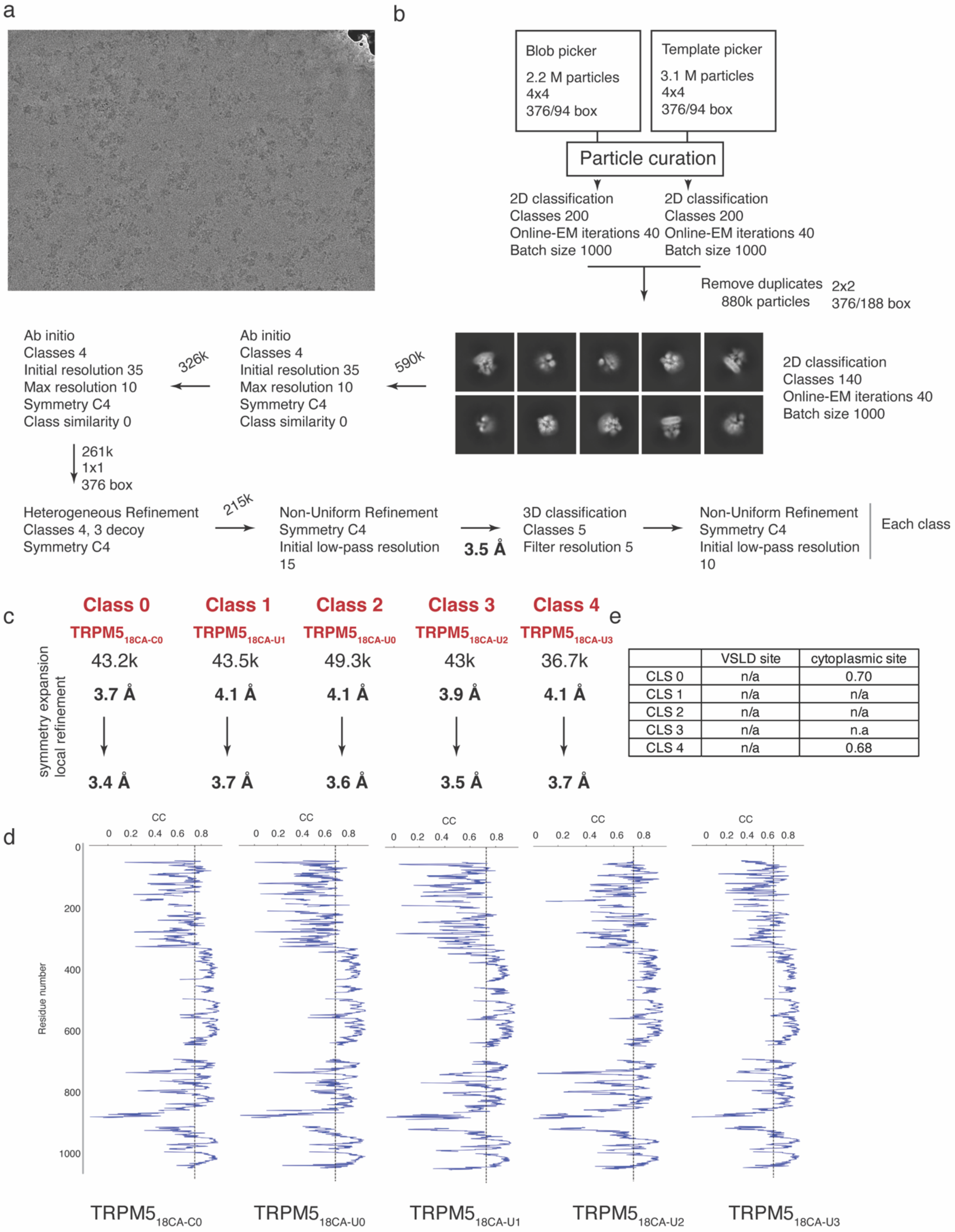



e

| | VSLD site | cytoplasmic site |
| --- | --- | --- |
| CLS 0 | n/a | 0.70 |
| CLS 1 | n/a | n/a |
| CLS 2 | n/a | n/a |
| CLS 3 | n/a | n.a |
| CLS 4 | n/a | 0.68 |

**Supplementary Data Fig. 7 Cryo-EM processing workflow for 18 °C 2 mM $CaCl_2$ a** Representative micrograph. **b** Processing workflow. **c** The populations identified at 18 °C in the presence of $Ca^{2+}$. For each, the number of particles, and resolutions of the full and focused maps, are listed. All models were built. **d** Per residue correlation coefficient (CC) plots for each built model calculated based on the focused map. **e** Correlation coefficient for modeled $Ca^{2+}$ ions calculated based on the focused map.

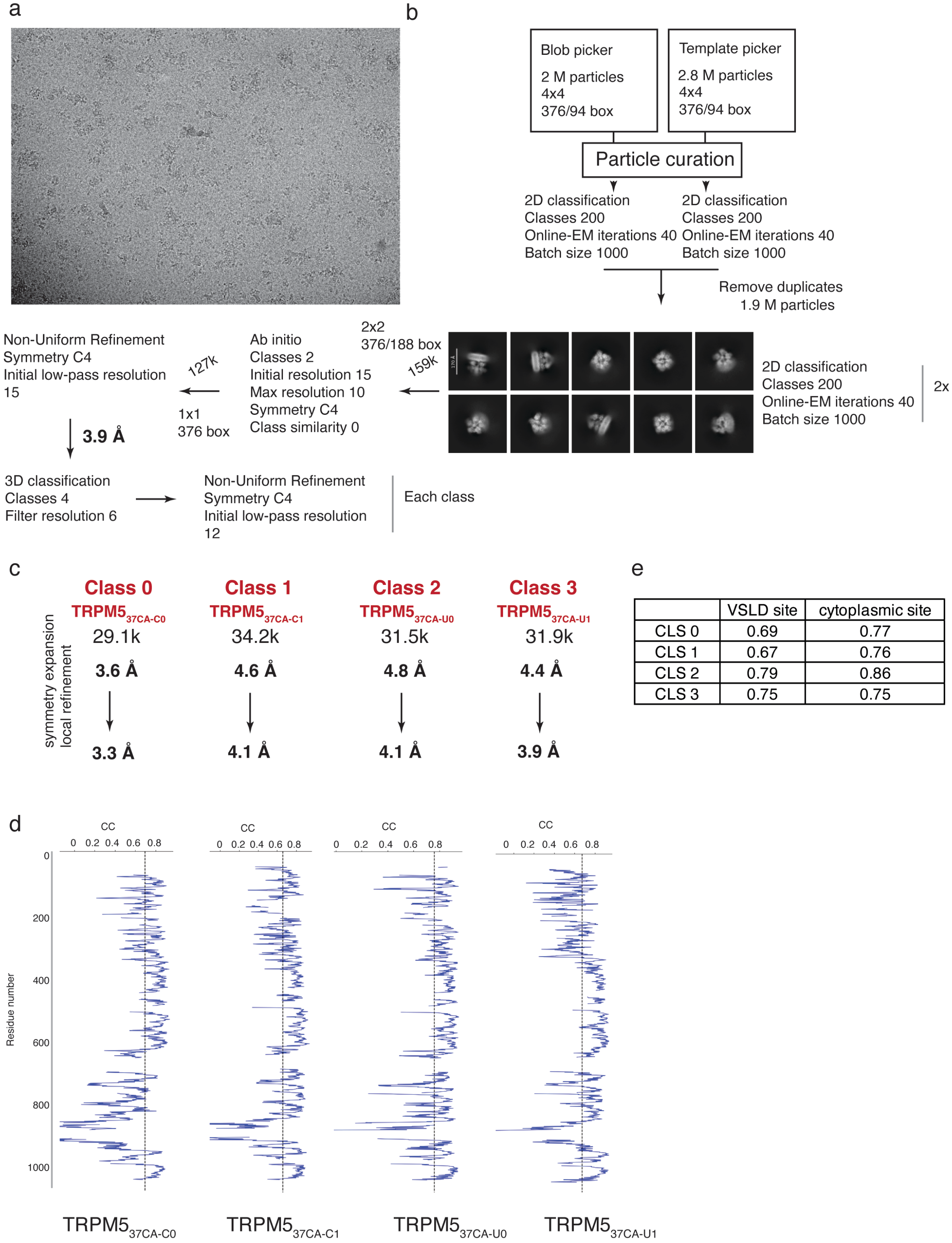


e

| | VSLD site | cytoplasmic site |
| --- | --- | --- |
| CLS 0 | 0.69 | 0.77 |
| CLS 1 | 0.67 | 0.76 |
| CLS 2 | 0.79 | 0.86 |
| CLS 3 | 0.75 | 0.75 |

**Supplementary Data Fig. 8 Cryo-EM processing workflow for 37 °C 2 mM $CaCl_2$ a** Representative micrograph. **b** Processing workflow. **c** The populations identified at 37 °C in the presence of $Ca^{2+}$. For each, the number of particles, and resolutions of the full and focused maps, are listed. All models were built. **d** Per residue correlation coefficient (CC) plots for each built model calculated based on the focused map. **e** Correlation coefficient for modeled $Ca^{2+}$ ions calculated based on the focused map.

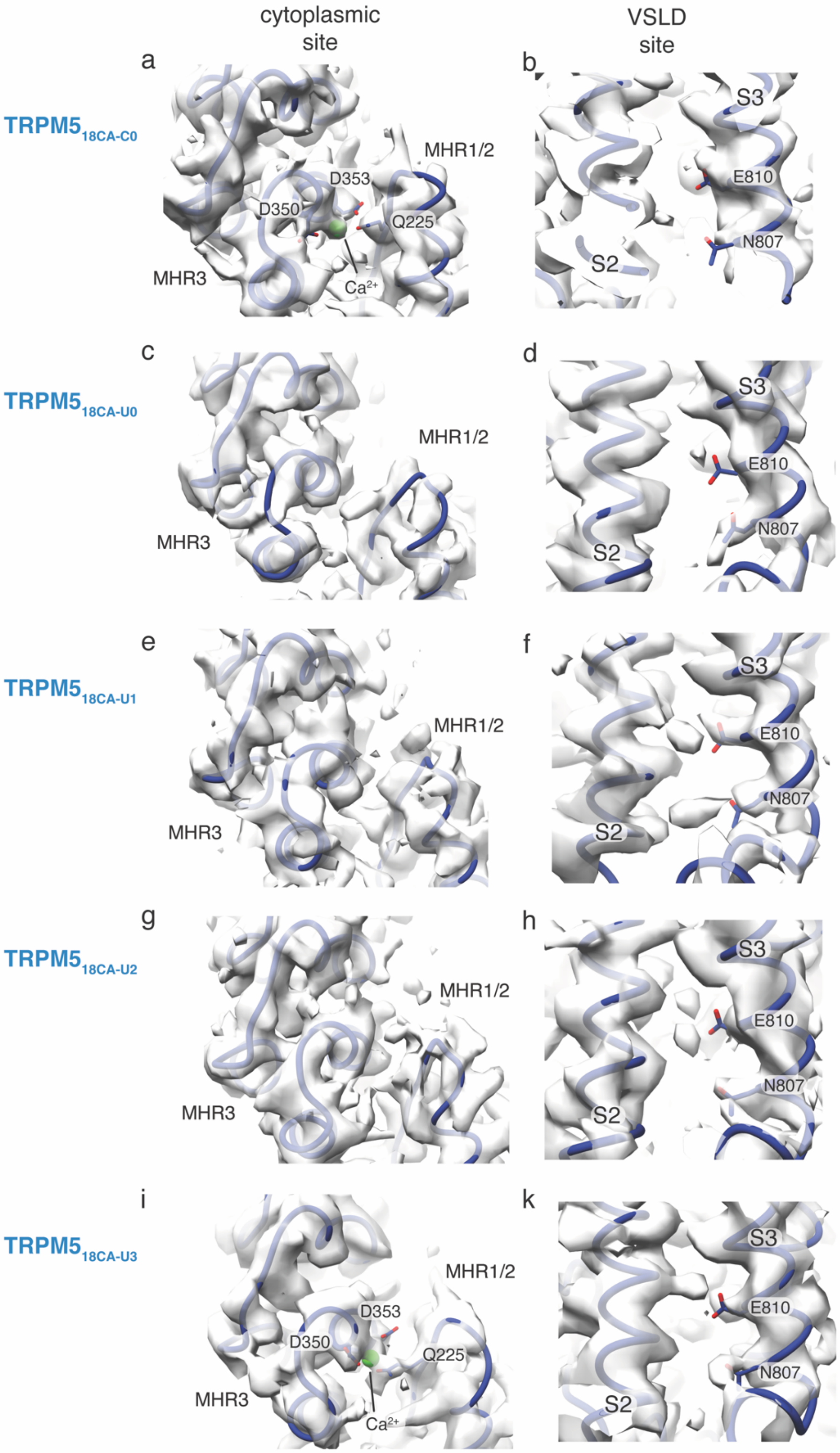


**Supplementary Data Fig. 9 $Ca^{2+}$ binding sites in structures captured at 18 °C in the presence of 2 mM $CaCl_2$ a-b** Close-up of the cytoplasmic (a) and VSLD (b) sites in $TRPM5_{18CA-C0}$

contoured at 0.18 and 0.25 **c-d** Close-up of the cytoplasmic (c) and VSLD (d) sites in $TRPM5_{18CA-U0}$ contoured at 0.18 and 0.25 **e-f** Close-up of the cytoplasmic (e) and VSLD (f) sites in $TRPM5_{18CA-U1}$ contoured at 0.18 and 0.22 **g-h** Close-up of the cytoplasmic (g) and VSLD (h) sites in $TRPM5_{18CA-U2}$ contoured at 0.18 and 0.25 **i-k** Close-up of the cytoplasmic (i) and VSLD (k) sites in $TRPM5_{18CA-U3}$ contoured at 0.18 and 0.25.

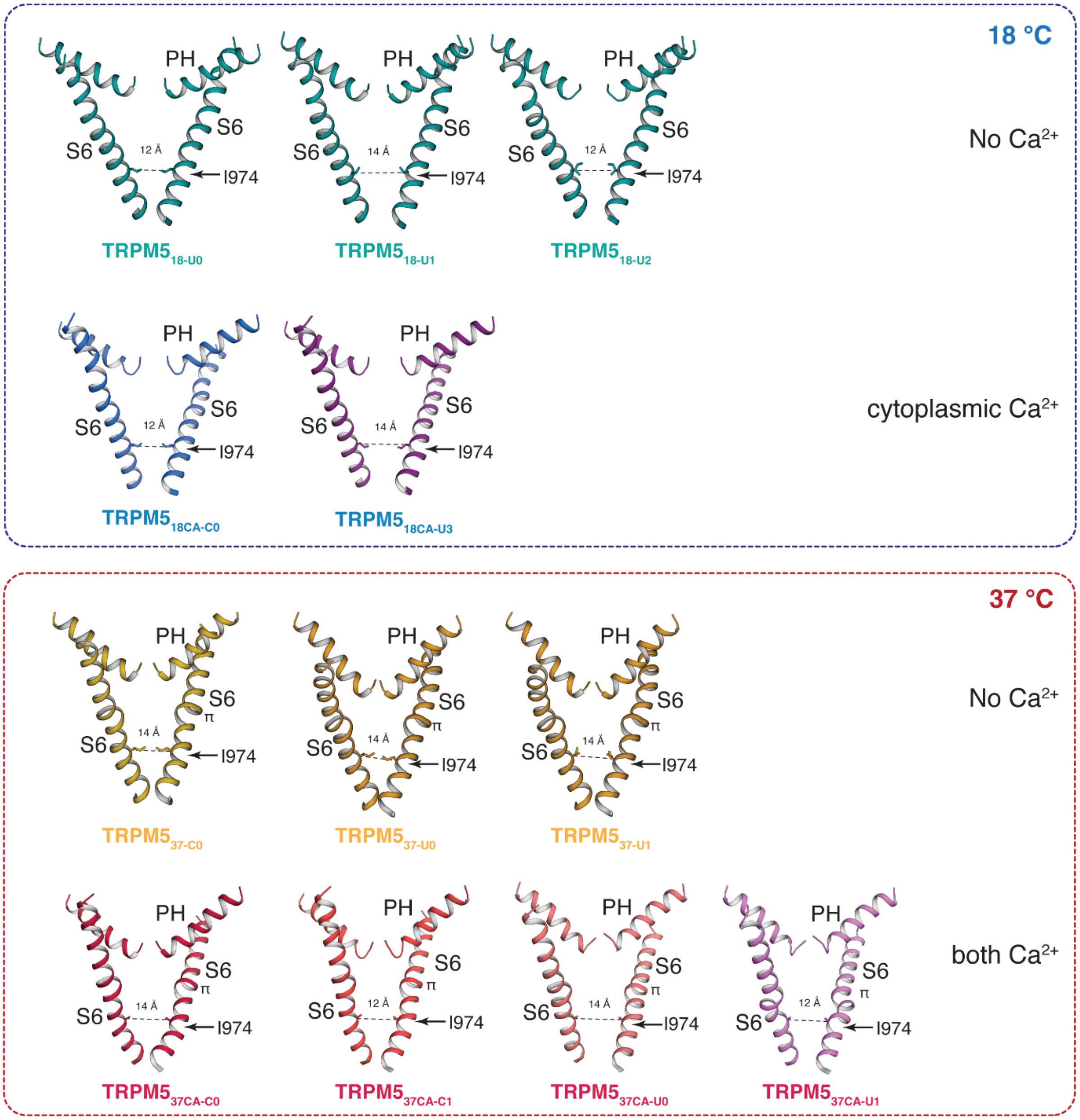



**Supplementary Data Fig. 10 Comparison of the pore-lining structures, S6 and the pore helix (PH) in the presence and absence of $Ca^{2+}$ captured at 18 °C and 37 °C** The dashed lines indicate the distance between the $C\alpha$ of I974 of opposing protomers.

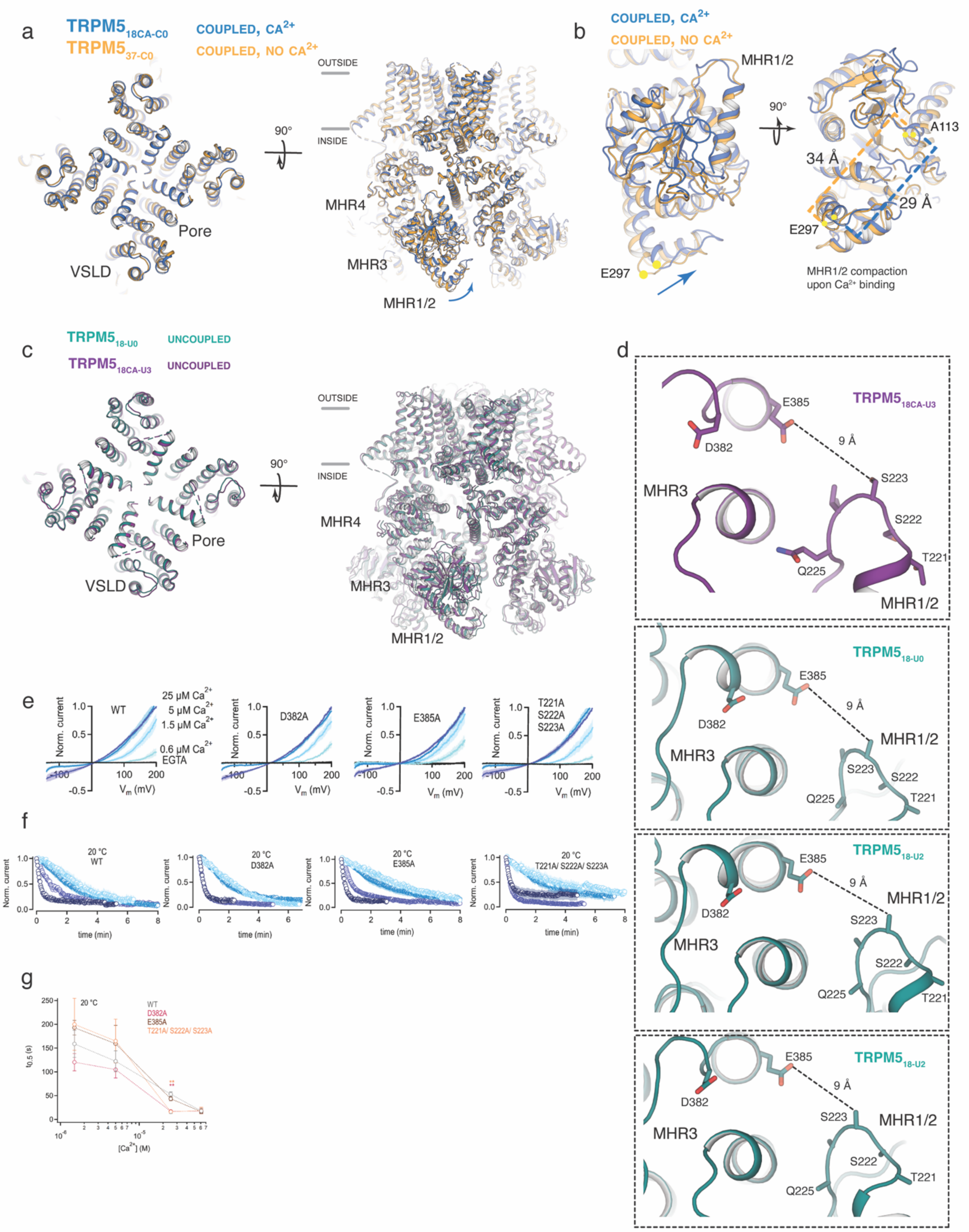


**Supplementary Data Fig. 11 Changes induced by $Ca^{2+}$ binding at the cytoplasmic site a-b** Overlay of $TRPM5_{18CA-C0}$ (coupled, marine) with $TRPM5_{37-C0}$ (coupled, gold) viewed from the extracellular space (**left**) and the membrane plane (**right**). The main difference lies in the MHR1/2 domain, indicated by blue arrow. **b** close-up of the overlay at the MHR1/2 domain. MHR1/2 compacts upon $Ca^{2+}$ binding as indicated by the distance between A113 and E297 (indicated by yellow spheres in each structure). Dashed lines represent distances between the two residues. **c** Overlay of $TRPM5_{18\text{-}U0}$ (teal) and $TRPM5_{18CA\text{-}U3}$ (purple) shows that the only substantial difference in the two lies in the MHR1/2 domain, indicating that $TRPM5_{18CA\text{-}U3}$ populates the same conformational space as the other uncoupled structures. **d** Close-up of the interface between the MHR1/2 and MHR3 in $TRPM5_{18CA\text{-}U3}$ (top, purple) and uncoupled structures captured in the absence of $Ca^{2+}$ at 18 °C. This also indicates that $TRPM5_{18CA\text{-}U3}$ is similar to other uncoupled structures. **e** Normalized current-voltage relations for WT and mutant rTRPM5 channels obtained from inside-out patches in the absence (i.e. EGTA) and presence of distinct intracellular $Ca^{2+}$ concentrations. Currents were elicited by voltage ramps and normalized to the ramp magnitude at +200 mV in the presence of 25 μM $Ca^{2+}$. Data are shown as mean ± SEM (WT, n = 4; D382A, n = 5; E385A, n = 4; T221A/S222A/S223A, n = 7). **f** Normalized current time courses of WT or mutant TRPM5 channel desensitization recorded from inside-out patches in the presence of distinct intracellular $Ca^{2+}$ at 20 °C. Currents were elicited by trains of voltage steps to ± 140 mV and normalized to the peak current magnitude at t = 0. Data at +140 mV are shown as mean ± SEM (WT – 1.5 μM $Ca^{2+}$, n = 5; 5 μM $Ca^{2+}$, n = 5; 25 μM $Ca^{2+}$, n = 5; 61 μM $Ca^{2+}$, n = 5; D382A – 1.5 μM $Ca^{2+}$, n = 5; 5 μM $Ca^{2+}$, n = 5; 25 μM $Ca^{2+}$, n = 6; 61 μM $Ca^{2+}$, n = 5; E385A – 1.5 μM $Ca^{2+}$, n = 4; 5 μM $Ca^{2+}$, n = 5; 25 μM $Ca^{2+}$, n = 6; 61 μM $Ca^{2+}$, n = 5; T221A/S222A/S223A – 1.5 μM $Ca^{2+}$, n = 5; 5 μM $Ca^{2+}$, n = 5; 25 μM $Ca^{2+}$, n = 5; 61 μM $Ca^{2+}$, n = 4). **g** Summary plot describing the kinetics of desensitization for WT and mutant TRPM5 as a function of intracellular $Ca^{2+}$ measured at 20 °C. The time required for currents to decrease by 50% of their initial value ($t_{0.5}$) was quantified from experiments as in (**f**), and shown for each experimental condition as the mean ± SEM. A two-tailed paired t-test was used to compare between WT and mutants at each condition. Only the $t_{0.5}$ for E385A and the T221A/S222A /S223A triple mutant were significantly different from WT at 20 °C and 25 μM $Ca^{2+}$ (denoted by **, $p_{E385A}$ = 0.000138717 and $p_{TSS}$ = 0.000111813).

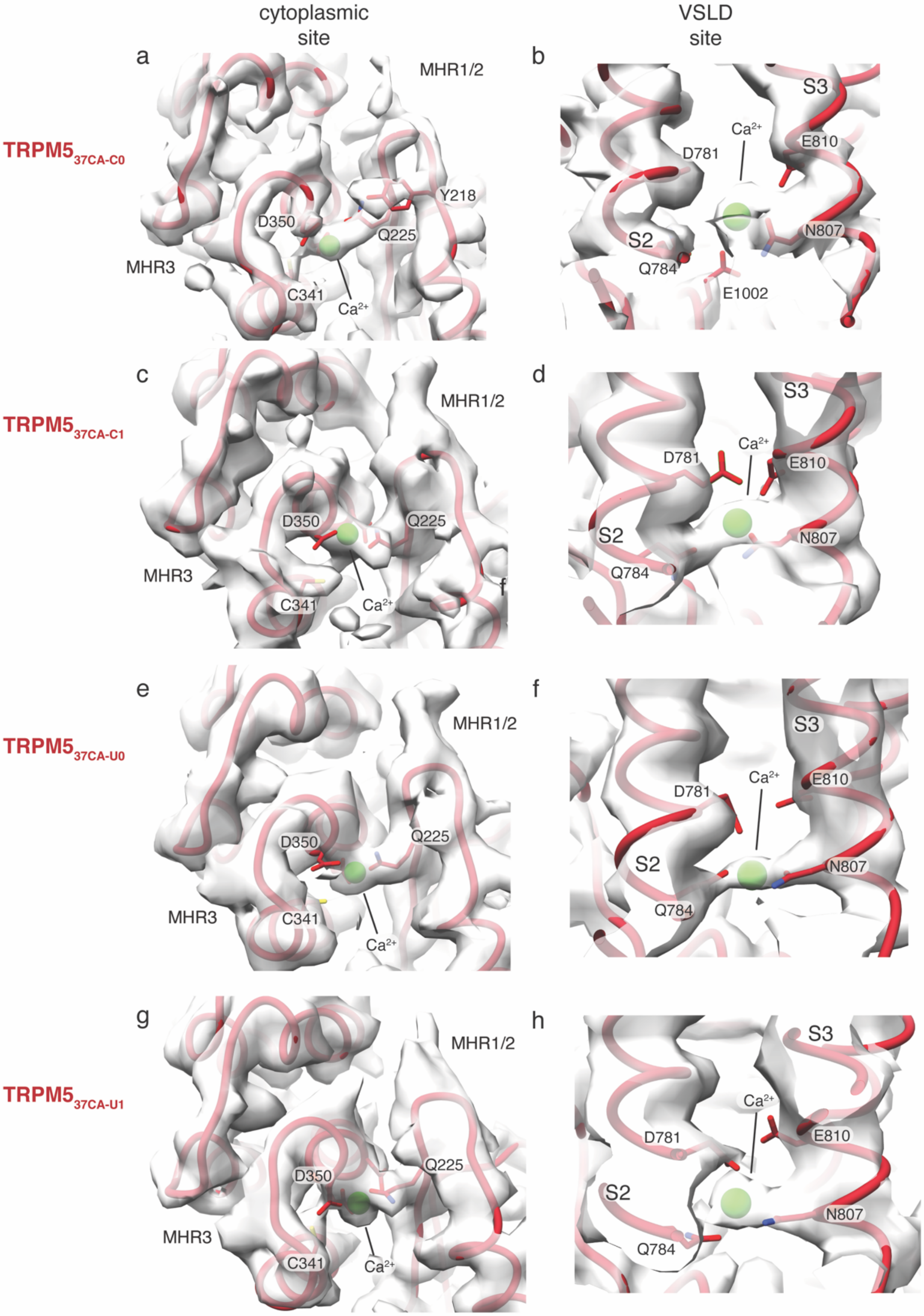


**Supplementary Data Fig. 12 $Ca^{2+}$ binding sites in structures captured at 37 °C in the presence of 2 mM $CaCl_2$ a-b** Close-up of the cytoplasmic (a) and VSLD (b) sites in $TRPM5_{37CA-C0}$

contoured at 0.23 **c-d** Close-up of the cytoplasmic (c) and VSLD (d) sites in $TRPM5_{37CA-C1}$ contoured at 0.2 **e-f** Close-up of the cytoplasmic (e) and VSLD (f) sites in $TRPM5_{37CA-U0}$ contoured at 0.22 **g-h** Close-up of the cytoplasmic (g) and VSLD (h) sites in $TRPM5_{37CA-U1}$ contoured at 0.19.

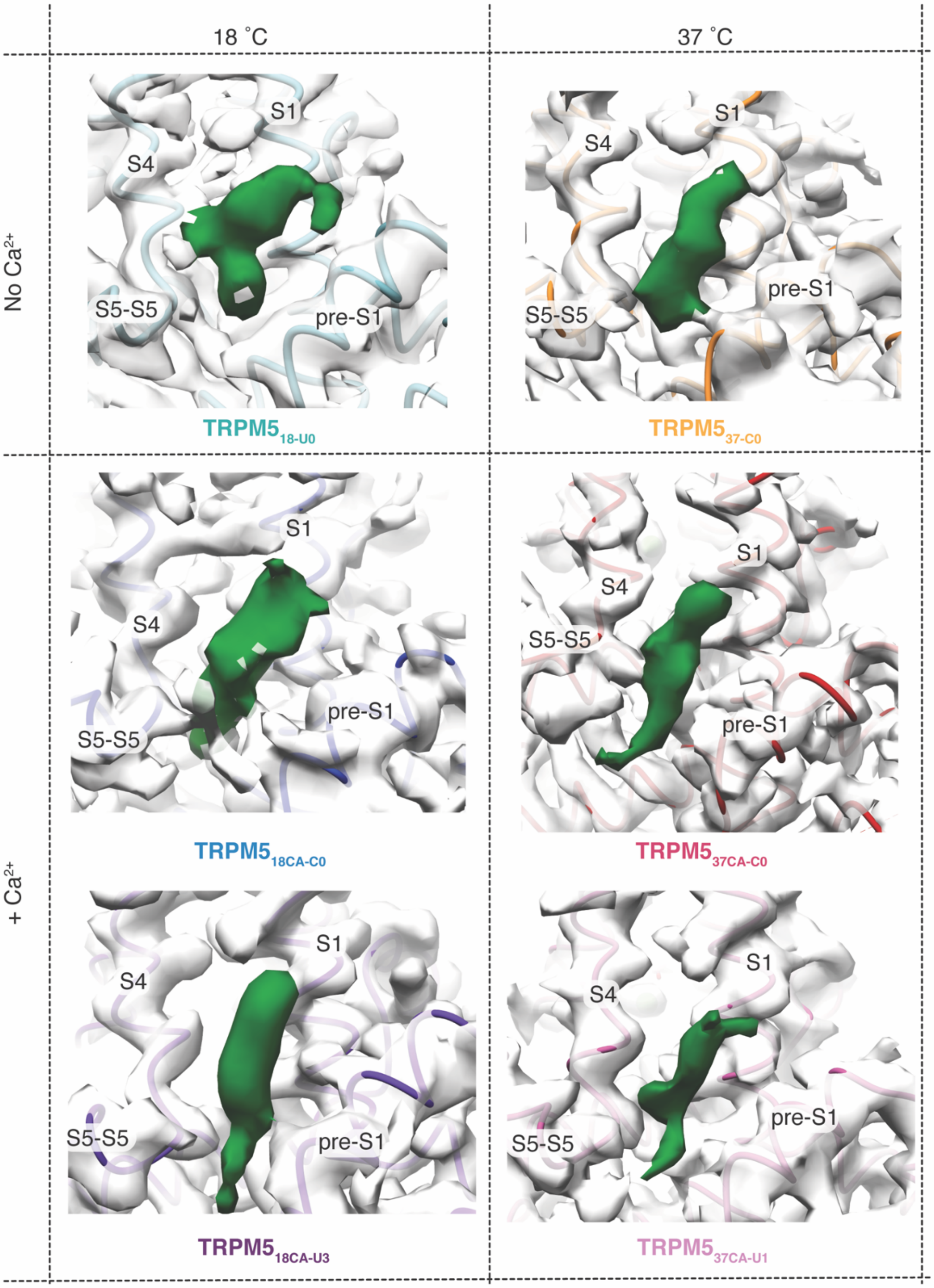



**Supplementary Data Fig. 13 Putative $PIP_2$ density** Close-up of the putative $PIP_2$ site in $Ca^{2+}$-free structures ($TRPM5_{18-U0}$ and $TRPM5_{37-C0,}$ contoured at 0.18 and 0.24 respectively); in structures with an occupied cytoplasmic $Ca^{2+}$ site ($TRPM5_{18CA-C0}$ and $TRPM5_{18CA-U3,}$ contoured at 0.2 and 0.24, respectively); and in structures with both $Ca^{2+}$ sites occupied ($TRPM5_{37CA-C0}$ and

$TRPM5_{37CA-U1,}$ contoured at 0.255 and 0.21, respectively.). The putative PIP2 density is highlighted in green. The model is shown in ribbon representation for each structure.

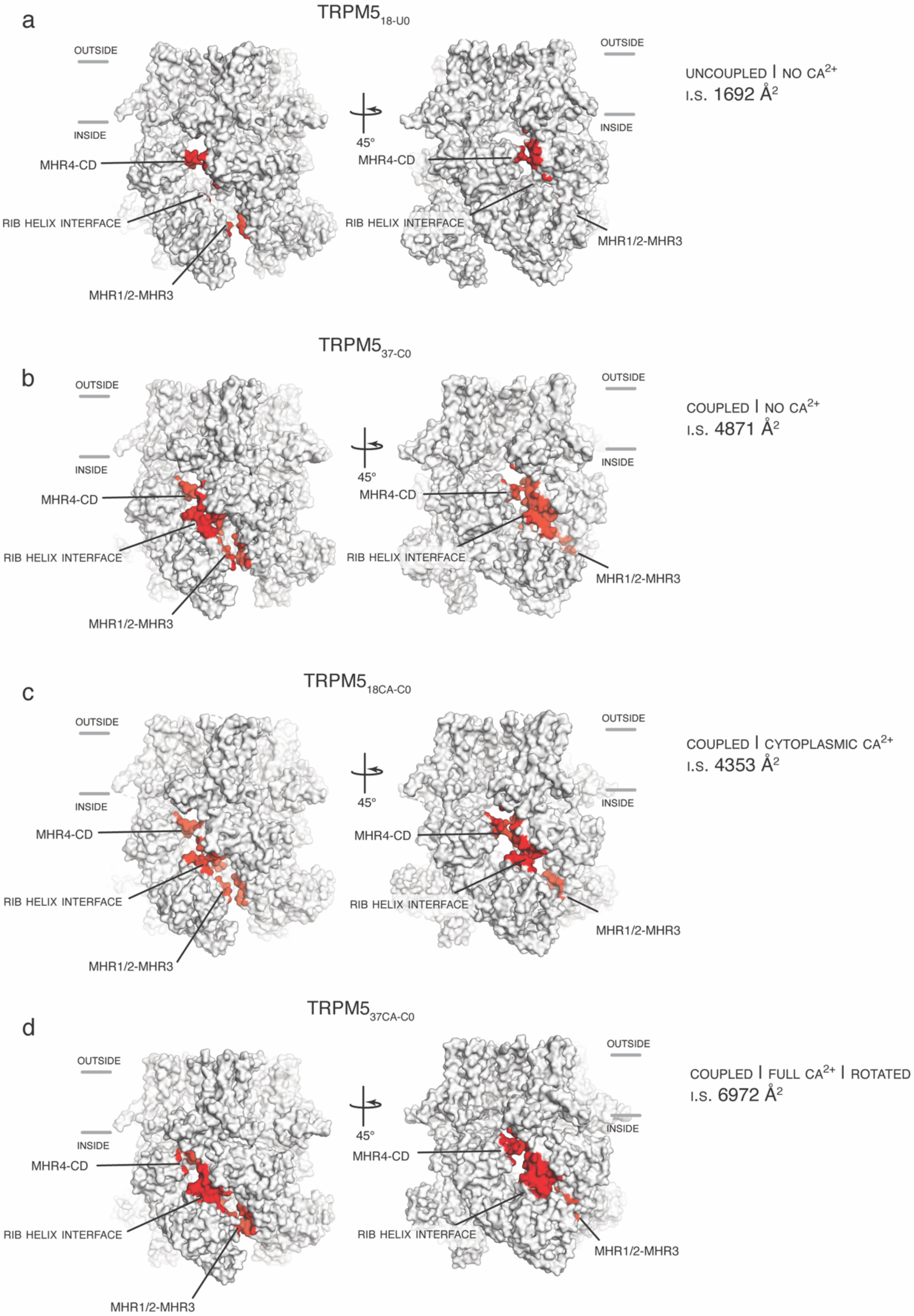



**Supplementary Data Fig. 14 Interface surface calculations** The surface area calculated between the cytoplasmic domains of neighboring protomers. The cut-off was set to 10 Å. All models are shown in surface representation. The interface that falls within the cut-off is colored in red. The area of the interacting surface (i.s.) is given to the right of the structure. **a** uncoupled structure, $TRPM5_{18-U0}$ **b** coupled $Ca^{2+}$-free structure at 37 °C, $TRPM5_{37-C0}$ **c** coupled structure, $Ca^{2+}$ bound to the cytoplasmic site at 18 °C, $TRPM5_{18CA-C0}$ **d** coupled and engaged structure, $Ca^{2+}$ bound to both sites at 37 °C, $TRPM5_{37CA-C0.}$

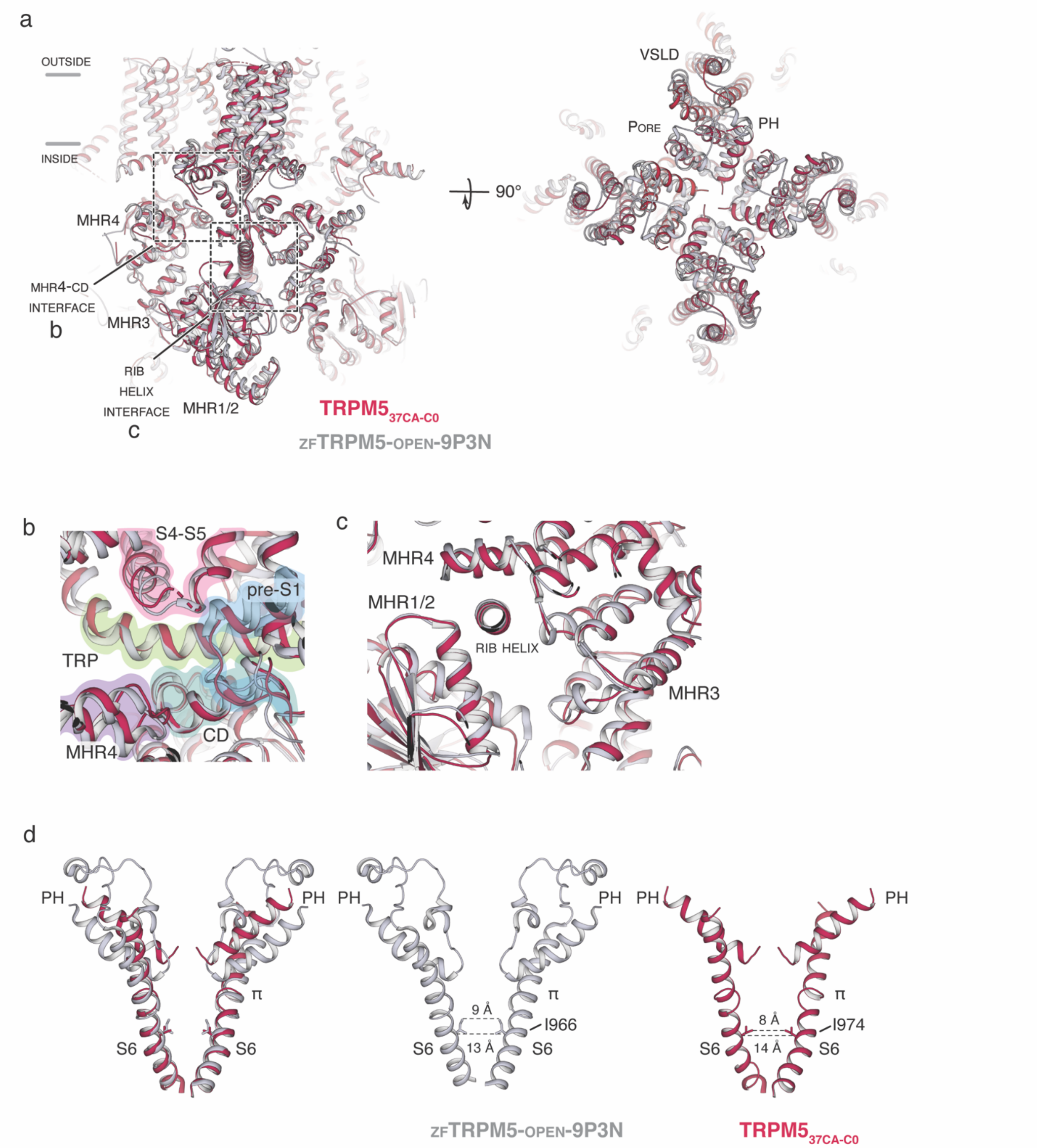


**Supplementary Data Fig. 15 Comparison with the open conformation of the zebrafish TRPM5 (PDB ID 9P3N) a** View of the overlay between the $TRPM_{37CA-C0}$ (red) and 9P3N (grey) from the plane of the membrane and from the extracellular space. The rib helix interface and the MHR4-CD interface are indicated with a box. **b** Close-up of the overlay at the MHR4-CD interface. MHR4 is highlighted in purple, the coupling domain (CD) is highlighted in teal, pre-S1 is highlighted in blue, TRP domain is highlighted in green, and the S4-S5 linker is highlighted in magenta. **c** Close-up of the overlay at the rib helix interface. **d** Comparison of the pore-lining structures, S6 and the pore helix (PH). The dashed lines indicate the distance between the $C\alpha$ and side chains, respectively, of the gate residues I966 (zebrafish, 9P3N) and I974 (rat, $TRPM_{37CA-C0}$).
